# DinoMORPH: A Hematopathology Foundation Model Trained on over 30,000 Diverse Whole Slide Images

**DOI:** 10.64898/2026.12.18.775346

**Authors:** Alexandra E. Rangel, Muir J. Morrison, Lauren M. Zuromski, Paul English, Brendan D. O’Fallon, Jacob Durtschi, Archana Agarwal, Tracy I. George, Timothy M. Hanley, Jeffrey R. Jacobsen, Kristin H. Karner, Peng Li, Madhu P. Menon, Rodney R. Miles, Karen A. Moser, Robert S. Ohgami, Jay L. Patel, Anton V. Rets, Anna Shestakova, Kristi J. Smock, Margaret C. Williams, Ryan C. Shean, Katie Knight, Kiera Kearns, Krissy Shaw, Anna Bowen, Janani Sankar, Kiara Paulino, Nicholas C. Spies, David P. Ng

## Abstract

Hematopathology encompasses a broad spectrum of diseases characterized by significant diagnostic complexity, requiring expert synthesis of multiple bone marrow specimens prepared with variable histological stains in routine clinical workup. Computational pathology has rapidly evolved in recent years, where self-supervised learning methods have leveraged the growing availability of digitized slides to generate powerful representations capable of an array of downstream applications. To date, most state-of-the-art foundation models have narrowly centered on hematoxylin and eosin (H&E) solid tumor or cytomorphology datasets, failing to capture the inherent multi-stain and specimen heterogeneity of hematopathology practice. Herein we present the first hematopathology foundation model trained on a diverse corpus of bone marrow core biopsies, bone marrow aspirates, and peripheral blood whole slide images. Our model is the first to span a full range of pathology tasks, from slide-level assessment (cellularity, fibrosis, immunohistochemistry (IHC) scoring, differentials) to cell and disease classification, matching or exceeding state-of-the-art performance across all evaluations. Through multitask and multimodal integration our model demonstrates enhanced classification performance on challenging diagnostic targets, addressing a critical gap in computational tools for hematologic malignancies.

## Introduction

Hematologic malignancies represent a major source of cancer-related morbidity worldwide and are among the most diagnostically complex neoplasms in clinical practice. Under current World Health Organization (WHO) criteria, accurate classification requires integration of morphologic, immunophenotypic, molecular, and clinical findings ^1^. Unlike many solid tumor workflows, which often center on hematoxylin and eosin (H&E) whole-slide evaluation from a single specimen type, hematopathology relies on the coordinated interpretation of multiple specimen preparations, stains, and spatial scales. A single case may include bone marrow core biopsies, clot sections, aspirate or peripheral blood smears, and touch preparations, each contributing distinct information to the final diagnosis.

Vision transformers (ViTs) ^2^ and self-supervised learning (SSL) methods have emerged as the dominant paradigm for large-scale visual representation learning. In computational pathology, these methods are especially attractive because expert annotation is costly, limited, and often task-specific, while large volumes of unlabeled images are routinely generated in clinical workflows. Pathology-specific SSL pretraining, particularly with the DINOv2 framework ^3^, has consistently produced representations that outperform models initialized from natural image data, even when utilizing comparable architectures. These advances have established foundation models as a powerful framework for pathology, but they have also made clear that performance depends critically on the diversity, scale, and domain match of the pretraining data.

Despite this progress, most pathology foundation models have been developed primarily for solid tumors and H&E tissue morphology, including UNI, UNI2^4^, GigaPath ^5^, Virchow ^6^, and Virchow2^7^. Existing heme-focused models have addressed narrower settings, for example DinoBloom ^8^ trained on public white blood cell images, and demonstrated utility for cell classification and leukemia subtyping. Uni-Hema ^9^ and RedDino ^10^ focused on blood cell images and related multimodal or cell-level tasks. While these efforts are important, they do not capture the full diagnostic landscape of hematopathology. In particular, they do not address bone marrow core sections, which encode tissue-level architectural features that complement the high-resolution, individual-cell cytomorphologic detail provided by smears. More broadly, current models tend to be optimized either for tissue-only histopathology or for narrow cytology tasks, creating a fundamental mismatch with routine hematopathology, where diagnosis depends on integrating architectural and cytomorphology across multiple specimen types and stains.

Here we present DinoMORPH, the first hematopathology foundation model designed to address this gap across the specimen diversity, stain diversity, and diagnostic breadth that define routine hematopathology practice. DinoMORPH (Marrow-Origin Representation for Predictive Hematopathology) was pretrained on nearly 200 million images derived from bone marrow core biopsies, aspirate smears, and peripheral blood smears, spanning a diverse panel of histology stains. This scope is important because robust representation learning in hematopathology must accommodate substantial variability in tissue architecture, cytomorphology, specimen preparation, staining characteristics, and disease appearance. We show that DinoMORPH is competitive with leading pathology foundation models on tasks such as immunohistochemical grading, cellularity estimation, and fibrosis scoring, while surpassing prior approaches on cell and disease classification.

## Materials and Methods

### Data

The raw pretraining corpus comprises 30,090 whole slide images (WSIs) consisting of 8,970 cases accessioned from routine clinical hematopathology operations between 2019 and 2023 at a single reference laboratory (ARUP Laboratories, Salt Lake City, UT, USA), and are strictly independent of existing public datasets. Cases span seven categories predominated by myeloid neoplasms, non-neoplastic cases, and plasma cell neoplasms as shown in Figure 1A. Supplementary Table S1 details the granular breakdown of diagnoses and neoplasms represented in this dataset. Slides were generated as part of routine diagnostic workflows and were not prospectively enriched or curated for specific disease categories. Thus, these cases are not intended to comprehensively sample all hematopathologic disease entities and instead, they reflect the natural distribution of cases encountered in routine clinical practice. To avoid data leakage, all cases accessioned in 2024 were excluded entirely, including companion slides from the same accession, and reserved exclusively for downstream evaluation. In a typical case, multiple slides are prepared including a bone marrow core biopsy, bone marrow aspirate smear, peripheral blood smear, and often multiple ancillary stains (e.g. immunohistochemistry (IHC), reticulin, trichrome, iron, etc.) depending on the suspected diagnosis, prior clinical history, and morphologic findings. Clot sections were excluded from the pretraining data as their clinical utility is limited to a small subset of cases and are not standard across institutions. Figure 1B details the composition of all WSIs used for pretraining, which were scanned at 40x using Pramana HT-4 system (Evident Scientific, Waltham, MA).

**Figure 1.**
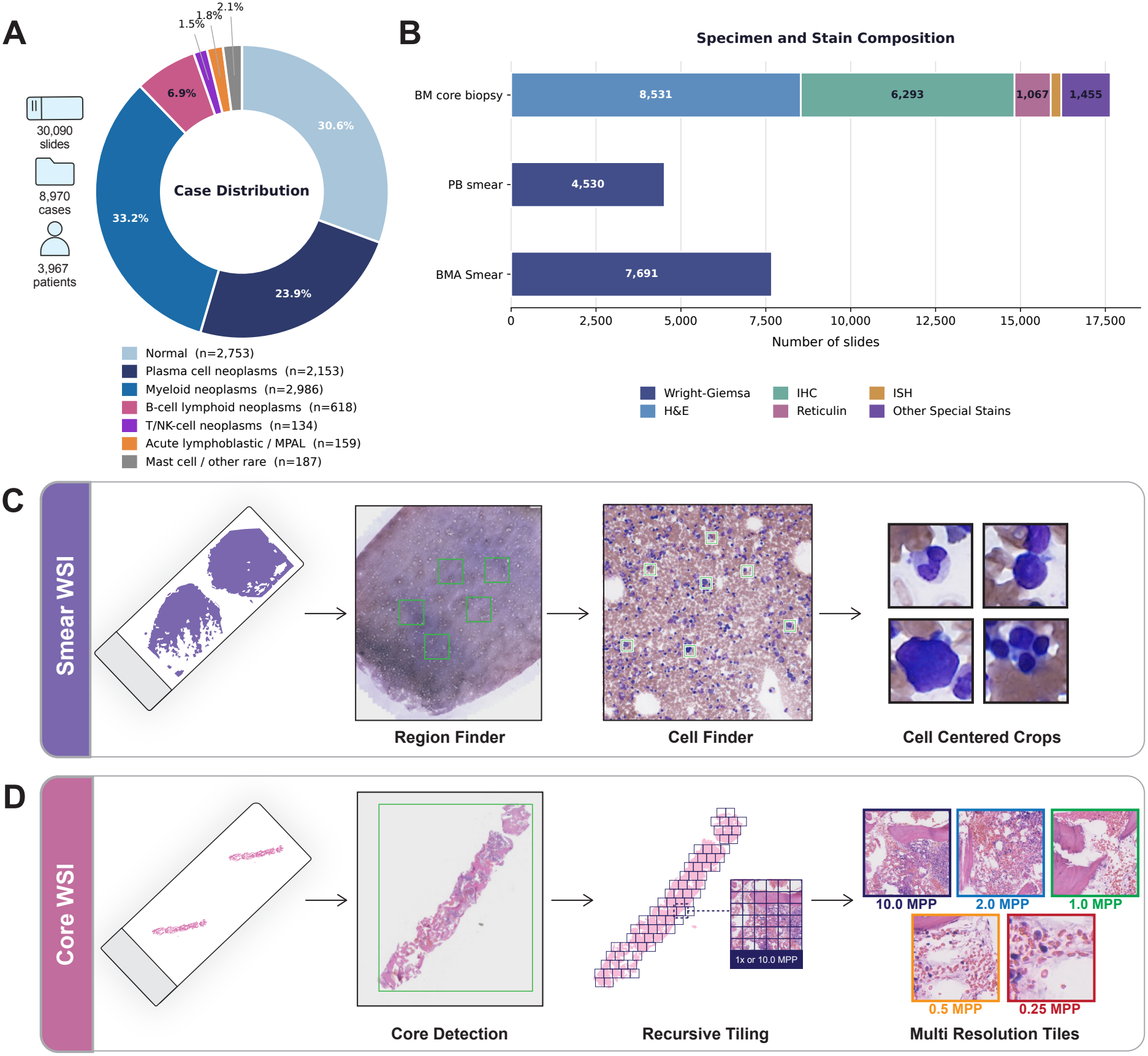
Overview of the pretraining corpus and preprocessing workflows. (A) Composition of the pretraining cohort by diagnostic category. Diagnostic composition is shown as the proportion of slides assigned to major hematopathologic categories, including normal non-neoplastic samples, plasma cell neoplasms, myeloid neoplasms, B-cell lymphoid neoplasms, T- and natural killer (NK)-cell neoplasms, acute lymphoblastic leukemia/mixed-phenotype acute leukemia (MPAL), and rare neoplasms including mast cell. (B) Breakdown of whole slide images (WSIs) by specimen and stain type. The pretraining dataset included Wright–Giemsa stained aspirate and peripheral blood smears, as well as core biopsies stained with H&E, different IHC stains, and special stains. (C) Smear whole-slide images were processed using a sequential pipeline consisting of suitable smear region detection, candidate cell detection, and generation of cell-centered crops for downstream representation learning. (D) Core biopsy whole-slide images were processed by first detecting tissue-containing core regions, followed by recursive tiling to generate multi-resolution image tiles spanning low to high magnification tissue context. Abbreviations: BM=bone marrow; BMA=bone marrow aspirate; PB=peripheral blood; IHC=immunohistochemistry; H&E=hematoxylin and eosin; ISH=in situ hybridization.

### WSI Pre-Processing

#### Cell Detection and Patch Extraction from Smears

Single-cell image patches were generated from bone marrow aspirate and peripheral blood smear WSIs using a two-stage deep-learning pipeline for automated white blood cell localization (Figure 1C). In the first stage, an in-house region-selection model identifies tiles with adequate cellular density and focus, excluding background and low-quality regions. Suitable tiles were labeled during the annotation process, where images were qualitatively assessed as adequate or inadequate for downstream processing. In the second stage, a dedicated object detection model localizes individual white blood cells within the selected regions and outputs bounding box coordinates.

Inference is performed by scanning overlapping tiles across each WSI at full resolution. Predicted bounding boxes are mapped to global slide coordinates and consolidated using non-maximum suppression to remove duplicate detections arising from tile overlap. The final output is a comma-separated values (CSV) file containing the pixel coordinates of each detected leukocyte. Single-cell image patches are then extracted by cropping fixed-size regions (96 x 96 pixels, approximately 24 µm × 24 µm) centered on each detected leukocyte to minimize background and contamination from neighboring cells. See Supplementary Methods Section 1.1 for additional details and Supplementary Figures S1, S2, and S3 for validation metrics and example detections. This pipeline yields standardized leukocyte image crops suitable for large-scale pretraining and downstream modeling. For computational efficiency, our pipeline terminated after detecting 10,000 cells in each smear, and most smears reached this limit. 96,462,841 cell patches were extracted for the final pretraining dataset.

#### Core Tissue Detection and Multi-Resolution Tiling

To restrict pretraining to diagnostically relevant bone marrow core biopsy tissue and exclude embedded control material, we implemented an automated core detection and multi-resolution tiling pipeline (Figure 1D). For each WSI, the associated low-resolution thumbnail was analyzed using a Faster R-CNN object detection model trained to localize bone marrow core regions. The detector was trained on approximately 900 manually annotated thumbnails curated in LabelStudio (v1.9.2), with bounding boxes delineating core tissue and excluding control sections and background.

Detected core regions were mapped back to the full-resolution slide coordinate system and used to define regions of interest for downstream tiling. Within each detected core region, recursive tiling was performed to generate image patches across multiple clinically relevant magnifications 1, 5, 10, 20, and 40x, which correspond to image resolutions at 10.0, 2.0, 1.0, 0.50, 0.25 microns per pixel (*MPP*), respectively. *MPP* is the physical size of each pixel in an image which provides a standardized unit of spatial resolution. Tiles were extracted at each level on a regular grid to provide both coarse tissue context and granular cellular detail in the dataset. See Supplemental Methods Section 1.2 for additional details and Supplementary Figures S4 and S5 for validation metrics and example detections. This multi-scale representation enabled joint learning of architectural and cytologic features while avoiding contamination from control tissues and non-diagnostic regions. All subsequent pretraining and fine-tuning experiments used tiles derived exclusively from these automatically detected core regions. 92,386,952 core tiles were generated for the final pretraining dataset.

#### DINOv2 pretraining

The visual backbone was initialized with DINOv2 weights and pretrained using the self-supervised framework following the standard student–teacher self-distillation training procedure described in prior work ^3^. We introduced two domain-specific modifications to the standard DINOv2 formulation. First, we replaced the KoLeo entropy regularizer with a kernel density estimation (KDE)-based diversity term akin to Virchow2^7^. Unlike KoLeo, which depends on nearest-neighbor distances, the KDE objective provides bounded gradients for nearby points.

This avoids the numerical instability that can arise when mini-batches contain many highly similar tiles, as is common in histopathology due to strong spatial redundancy, while preserving the population-level effect of encouraging dispersed embeddings on the hypersphere. Second, we employed a stratified mini-batch sampling strategy in which each batch contained equal proportions of core biopsy tiles and single-cell patches, balancing tissue architecture and cellular morphology signals during representation learning. Pretraining was performed with distributed data-parallel training on 8 NVIDIA H100 graphics processing units (GPUs) using a per-GPU batch size of 64 (global batch size 512). We trained for 625,000 iterations on 188,849,743 total tiles (1.7 passes over the dataset) using the standard DINOv2 augmentation recipe (multi-crop with global and local views). To evaluate the effect of backbone capacity we trained ViT-Base, ViT-Large, and ViT-Giant variants under identical pretraining settings. See Supplementary Table S2 for training configuration details. The resulting pretrained backbone weights were kept frozen during downstream evaluation, with task-specific prediction heads trained on the extracted embeddings.

#### Pretraining Dataset Composition and Sampling Strategies

To study the impact of tissue context and cellular focus in representation learning, we evaluated multiple dataset mixtures during pretraining. In one configuration, training was performed exclusively on core biopsy tiles to emphasize architectural context, while in a second configuration training was restricted to single-cell patches to emphasize cytologic detail. The third default configuration for training combined both modalities, mixing core-level tiles and cell-level patches within each training epoch. To ensure fair comparison when evaluating dataset composition, all dataset mix experiments were conducted using the ViT-Base backbone to keep model capacity fixed.

We also evaluated a cluster-based curation method to improve the diversity of the tile-level training corpus by reducing redundancy among overrepresented visual patterns, preserving rare morphologies, and balancing representation across specimen types and staining modalities. In particular, we utilized the k-means clustering approach recently proposed for balancing large uncurated datasets ^11,12^ described in further detail in the Supplemental Methods Section 1.4 that uses targeted sampling across the embedding space to produce a more representative hematopathology dataset. We constructed three curated pretraining datasets from the full 188 million tile dataset of increasing scale: 100k, 1M, and 10M tiles and included randomly selected tiles at each scale for comparison. The intent was that each dataset preserves the diversity of the full scale images while enforcing a more balanced representation of morphological features, without requiring any manual annotation.

#### Evaluation

We assessed backbone quality through a broad set of downstream tasks rather than relying on interpretation pretraining metrics alone to assess the robustness and generalizability of the learned representations. Our evaluation suite includes both slide-level prediction tasks and cell-level classification tasks using internal and external datasets. These tasks span clinically relevant problems in hematopathology and encompass both architectural and cytologic morphology. For all evaluations, we compared DinoMORPH against leading pathology foundation models including UNI2, Virchow2, and GigaPath, as well as DINOBloom as a comparator for cytology tasks. We additionally included the original DINOv2 model (ViT-L LVD-142M), pretrained only on natural images as a baseline. See Table 1 and Supplementary Table S3 for summaries of the evaluation datasets.

**Table 1.** Evaluation summary for slide-level tasks. Slide metadata, training output, loss type, training splits of whole slide images (WSIs), and final evaluation metrics are detailed for each task. Specimen type abbreviations: BM=bone marrow; BMA=bone marrow aspirate; PB=peripheral blood. Loss type abbreviations: MSE=mean squared error; JSD=Jensen–Shannon divergence; CE=cross entropy; BCE=binary cross entropy. Metric type abbreviations: *RMS E*=root mean squared error; *MAE*=mean absolute error. Other abbreviations: IHC=immunohistochemistry; APL=acute promyelocytic leukemia; AML=acute myeloid leukemia; H&E=hematoxylin and eosin.

| **Task** | **Tissue, Stain** | **Output** | **Loss** | **Train/Test** | **Metric** |
|---|---|---|---|---|---|
| Cellularity | BM core biopsy<br>H&E | Continuous<br>(0–100%) | MSE | 7,084/184 | *R*<sup>2</sup> |
| Fibrosis grading | BM core biopsy<br>Reticulin | Continuous<br>(0–3) | MSE | 879/234 | *RMSE* |
| IHC scoring | BM core biopsy<br>CD138 | Continuous<br>(0–100%) | MSE | 909/413 | Macro *F*<sub>1</sub><br>(5-bin) |
| Cell differential | BMA smear<br>Wright Giemsa | 10-class | JSD | 7,954/868 | *MAE* |
| Smear diagnosis | BMA/PB smear<br>Wright Giemsa | Binary | BCE | 8,817/940 | *F*<sub>1</sub> |
| AML subtyping | PB smear<br>Wright Giemsa | 5-class | CE | 116/30 | Macro *F*<sub>1</sub> |
| APL-AML | PB smear<br>Wright Giemsa | Binary | BCE | 65/17 | *F*<sub>1</sub> |

#### Slide-level Prediction Tasks on Internal Data

To evaluate backbone performance on slide-level tasks, we focused on a representative set of problems encountered in routine hematopathology practice including cellularity estimation, fibrosis grading, CD138 immunohistochemical scoring, cell differential count, and diagnosis prediction. For slide-level tasks, we adopted an attention-based multiple instance learning (ABMIL) framework ^13–15^, in which each WSI is treated as a bag of precomputed tile embeddings and aggregated into a slide-level prediction through learned attention weights. We standardized the multiple instance learning (MIL) architecture across all evaluation tasks with a hidden dimension of 512, 256 prototypes, and a two layer post-aggregation multilayer perceptron. To enable fair comparison across encoders, we froze all backbone weights and trained only the MIL aggregation block and task-specific heads downstream. Internal evaluation datasets were derived exclusively from cases accessioned in 2024 which were withheld from pretraining. We acknowledge that with this temporal splitting approach, strict patient-level splitting was not implemented and patients with longitudinal follow ups may have prior accessions from 2019–2023 present in the pretraining set. Final performance metrics were reported as the mean across the 10 epochs achieving the optimal validation metric for all slide-level tasks, providing a stable estimate robust to single-epoch variance. See Table 1 for overview of slide-level evaluations.

Structured labels for downstream tasks were derived from unstructured free-text clinical reports with a large language model (LLM)-assisted report parsing pipeline via a locally hosted Llama 3.1 70B model using Ollama ^16^. Because each task required extraction of distinct clinical concepts, separate task-specific prompts and output schemas were developed for each endpoint. Prompts instructed the model to extract predefined fields from the report text and return structured outputs using constrained formats as appropriate for the task. Extracted labels were subsequently post-processed to normalize terminology, enforce valid value ranges, identify missing or indeterminate outputs, and omit samples where a label could not be reliably inferred from the report. This approach enabled scalable conversion of semantically heterogeneous inputs into task-specific supervision signals.

#### Cellularity

In a routine hematopathology workup, the H&E-stained bone marrow core biopsy is used to estimate overall marrow cellularity, defined as the visual estimate of percentage of the evaluable bone marrow space taken up by hematopoietic cellular tissue (by area) on a 2D section. Cellularity estimates are given as percentages, where normal cellularity ranges from 30% to 75% for adults aged 18 to 90 years old ^17^. Hypocellularity occurs when the marrow space is occupied by adipose tissue or fibrosis, whereas hypercellularity occurs in the setting of lineage expansion or neoplastic infiltration. Because cellularity is fundamentally an architectural property of the bone marrow core biopsy, this task provides a useful evaluation of whether pretrained features capture large-scale tissue context rather than local cytomorphology. Labels were extracted from pathology reports following the procedure described under *Slide-level Prediction Tasks on Internal Data*. In cases where a small range was reported (e.g., 20-30%), the midpoint was used as the case-level label. We used a bag size of 128 and tiles at 2.0 *MPP*, reflecting typical human practice of assessing cellularity at lower magnification. Using the shared MIL encoder described above, we trained a slide-level regression head for cellularity. The scalar model output was transformed with a sigmoid function and scaled to 0-100 to match the cellularity percentage target, and the model was optimized with mean squared error loss.

#### Fibrosis

Bone marrow fibrosis is characterized by increased reticulin and collagen fiber deposition within the marrow and is an important component of the pathologic assessment of myeloproliferative neoplasms and related disorders. In clinical practice, fibrosis is typically graded on a scale from 0 to 3 based on the degree and pattern of fiber accumulation assessed by reticulin silver and trichrome stains ^18^, ^1^; only reticulin stained slides were used in the present study. This task is therefore both clinically meaningful and methodologically challenging, as it requires the model to capture subtle architectural differences across broad tissue regions rather than relying on isolated local features. Report text was processed to extract fibrosis grades, with heterogeneous descriptions (“MF-2 to focally MF-3”) assigned midpoint values (e.g., 2.5) for consistency with discrete labels. Tiles at 0.5 *MPP* were used to balance architectural context with computational efficiency during training. Training inputs were standardized to a bag size of 512 tiles per case by downsampling or upsampling tiles as required. Fibrosis grading was framed as a continuous regression task to preserve metric structure in the label space and accommodate the well-documented inter-observer variability near stage boundaries ^19^. Continuous outputs were left unrounded (0–3) for evaluation.

#### IHC CD138 scoring

CD138 is a classic marker of plasma cells, and the proportion of CD138-positive cells among total hematopoietic cells is important in the evaluation of plasma cell neoplasms, such as multiple myeloma ^20^. Compared with purely architectural tasks such as cellularity or fibrosis, CD138 scoring probes whether pretrained features can support quantitative interpretation of immunohistochemical staining patterns in tissue sections. For cases with an available CD138 stain, we extracted the pathologist-estimated percent positivity from the clinical report using our LLM parsing pipeline. CD138 plasma cell percentages were predicted as a continuous value on a 0-100 scale using the ABMIL architecture with a scaled sigmoid output activation function. Tiles at 1.0 *MPP* were chosen to balance tissue-level context and also the distinct visual features of plasma cells. To reflect the clinical relevance of the lower percentage range (0–30%), the model was trained using mean squared error loss on the *square root* of percent positive cells, rather than training on the percent positive directly. This reduces the relative contribution of large errors at high plasma cell burdens, where precise quantification is less clinically consequential, while penalizing errors in the diagnostically critical low range more heavily. Predicted and ground truth percentages were binned into five clinically motivated categories based on the International Myeloma Working Group guidelines ^20^: < 5%, 5-10%, 10-20%, 20-60%, and ≥60%, and macro-averaged *F*_1_ score was computed across these bins. Macro-averaged *F*_1_ was used to equally weight performance across classes, which makes performance less dominated by the most common classes.

#### Cell Differential Count

A standard component of bone marrow aspirate (BMA) smear review is the differential count, in which a hematopathologist enumerates the major hematopoietic cell populations on a predetermined total cell number (typically 300 cells). This task provides a test of whether the pretrained backbone captures granular cytomorphologic distinctions among related cell states. For this evaluation, the labels were structured as population fractions for the 10 cell types consistently reported in our clinical workflow: blasts, promyelocytes, myeloids, monocytes, eosinophils, basophils, erythroids, plasma cells, lymphocytes, and mast cells. When reports included finer-grained subclassification, such as further subdivision of the myeloid lineage, these categories were aggregated into the broader canonical classes to ensure a consistent label space across cases.

Cell differential counts were predicted across ten cell types using the MIL framework described above. The model produces logits transformed via a softmax function to produce predicted percentages that are non-negative and sum to 100% to match the structure of differential labels. Training was performed using Jensen–Shannon Divergence (JSD), treating predictions and labels as probability distributions over cell types rather than independent regression targets. This reflects the compositional nature of the task, where changes in one cell type affect the relative proportions of others.

#### Predicting diagnoses from BMA smears

Morphological assessment of leukocytes from marrow aspirate smears is essential for diagnosis. We evaluated whether sets of DinoMORPH cell representations from a case can be used to predict common diagnoses. Prior studies have suggested that multitask training (e.g. ^21^, ^22^) and ancillary contrastive objectives may improve model performance ( ^23^, ^24^), but the effects of model architecture and the relative benefits of contrastive and single versus multitask objectives remain poorly explored.

To better understand the impact of contrastive loss, model architecture, and multitask training for diagnosis tasks we conduct a series of experiments. We examine both an ABMIL and transformer-based slide encoder that generates a single case-level representation vector, upon which one or more supervised classification or contrastive task heads are joined. We use in-house datasets of cell images for cases with acute myeloid leukemia (AML), chronic lymphocytic leukemia (CLL), myelodysplastic syndromes (MDS), myeloproliferative neoplasms (MPNs), plasma cell neoplasms (PCN), and bone marrow aspirates lacking clinically significant aberrations or disease processes, which we refer to as “Normal” for simplicity, as well as an external dataset of cytogenetically defined AML subtypes ^25^. We treat each task as an independent predictor, with binary outcomes for the diagnostic tasks and multiclass loss for the AML subtype task, thus allowing for multiple positive diagnoses in a single case. For the contrastive objective we use next-generation sequencing (NGS) data from the in-house myeloid malignancies gene panel clinical test. Details of model architecture and training data are given in Supplementary Methods 1.3. Supplementary Figure S14 shows the training architecture.

#### External Evaluation Across Cytomorphology Datasets

In addition to internal slide-level tasks, we evaluated DinoMORPH on five publicly available cytomorphology classification datasets (Supplementary Table S3). These datasets focus on both single-cell and patient-level tasks and originate from external laboratories, providing a useful test of transferability under distribution shift in specimen preparation, staining, imaging, and case mix. We used the double-labeled Raabin dataset ^26^, a subset of the Raabin white blood cell (Raabin-WBC) collection in which two experts agreed on each label. While the Raabin dataset contains exclusively white blood cells, the Acevedo dataset ^27^ includes white blood cells ( ≈77% of images), red blood cells ( ≈9%), and platelets ( ≈14%), thereby increasing class diversity. The Raabin and Acevedo images are drawn from normal peripheral blood smears. In contrast, the Munich Leukemia Laboratory Matek dataset ^28^ consists of white blood cells from bone marrow smears of patients with a wide range of hematologic diseases. This makes Matek more clinically challenging, as it contains immature and precursor cell populations typical of marrow aspirates and exhibits more severe class imbalance.

Single-cell classification was performed using a multilayer perceptron trained on frozen image embeddings. The classifier comprised two hidden fully connected layers with 512 and 128 units, each followed by GELU activation, and a final linear projection to the cell-class logits. This setup isolates the quality of the pretrained embeddings while still allowing a modest degree of nonlinear adaptation to the downstream task. Models were optimized with multiclass cross-entropy loss using integer encoded cell type labels. Because cell class frequencies were highly imbalanced, validation performance was summarized using 3 epochs achieving the highest macro-averaged *F*1. We additionally performed k-nearest neighbor (kNN, *k* = 11) classification and compared performance with multilayer perceptron (MLP) classifiers trained on the same frozen embeddings across the Matek, Raabin, and Acevedo datasets. We further assessed label efficiency in a few-shot-inspired setting by restricting the labeled training set to 1%, 10%, 50%, and 100% of the Matek training data. The original class distribution was preserved as best a possible (with a minimum of one training example per class). As the training set size is reduced, the near-zero per-class performance increases, therefore both macro *F*_1_ and accuracy were reported for this experiment.

To further test generalization, we include two external datasets for diagnosis-level classification. The AML-Hehr (Helmholtz) dataset is comprised of peripheral smears from 189 patients diagnosed with four prevalent AML subtypes with genetic abnormalities and a group of healthy stem cell donors. The APL-AML dataset consists of peripheral smears from 106 patients diagnosed with acute leukemia and separated into two classes: acute promyelocytic leukemia (APL) versus other subtypes ^29^. Given the small dataset sizes for both of these tasks, we adopted the published five-fold partitions from Genbloom ^24^ to reduce sensitivity to individual splits.

## Results

### Structure of the Learned Embedding Space

To assess whether our tile encoder captured biologically meaningful cytomorphological features, we applied uniform manifold approximation and projection (UMAP) ^30^ to the embeddings generated from our single cell and core tiles. UMAP is a non-linear dimensionality reduction technique that preserves local and global structure which enables projection of high-dimensional data into a 2D space to visually inspect semantic clustering. As shown in Figure 2 the resulting embedding reveals clear separation between the three major hematopoietic lineages: granulocyte, erythroid, and lymphoid, without any lineage-level supervision during embedding generation. Within the granulocytic series, cells arrange in a continuous gradient reflecting maturation order, progressing from blast to segmented neutrophil, suggesting the encoder captured progressive morphological changes associated with granulopoiesis. Erythroblasts and proerythroblasts form a distinct cluster separated from the myeloid region, while lymphocytes and plasma cells occupy a spatially isolated region consistent with their distinct morphology. Figure 2 excludes several cell types, notably eosinophils, whose embeddings proved so vastly different from all other cells as to cause collapse of the UMAP into “eosinophil” and “not-eosinophil” clusters. These results suggest that the tile encoder learned a feature space that recapitulates known hematopoietic relationships in an unsupervised manner, supporting its utility as a feature extractor for downstream cell classification. Supplementary Figure S6 shows the full set of annotated cell categories.

**Figure 2.**
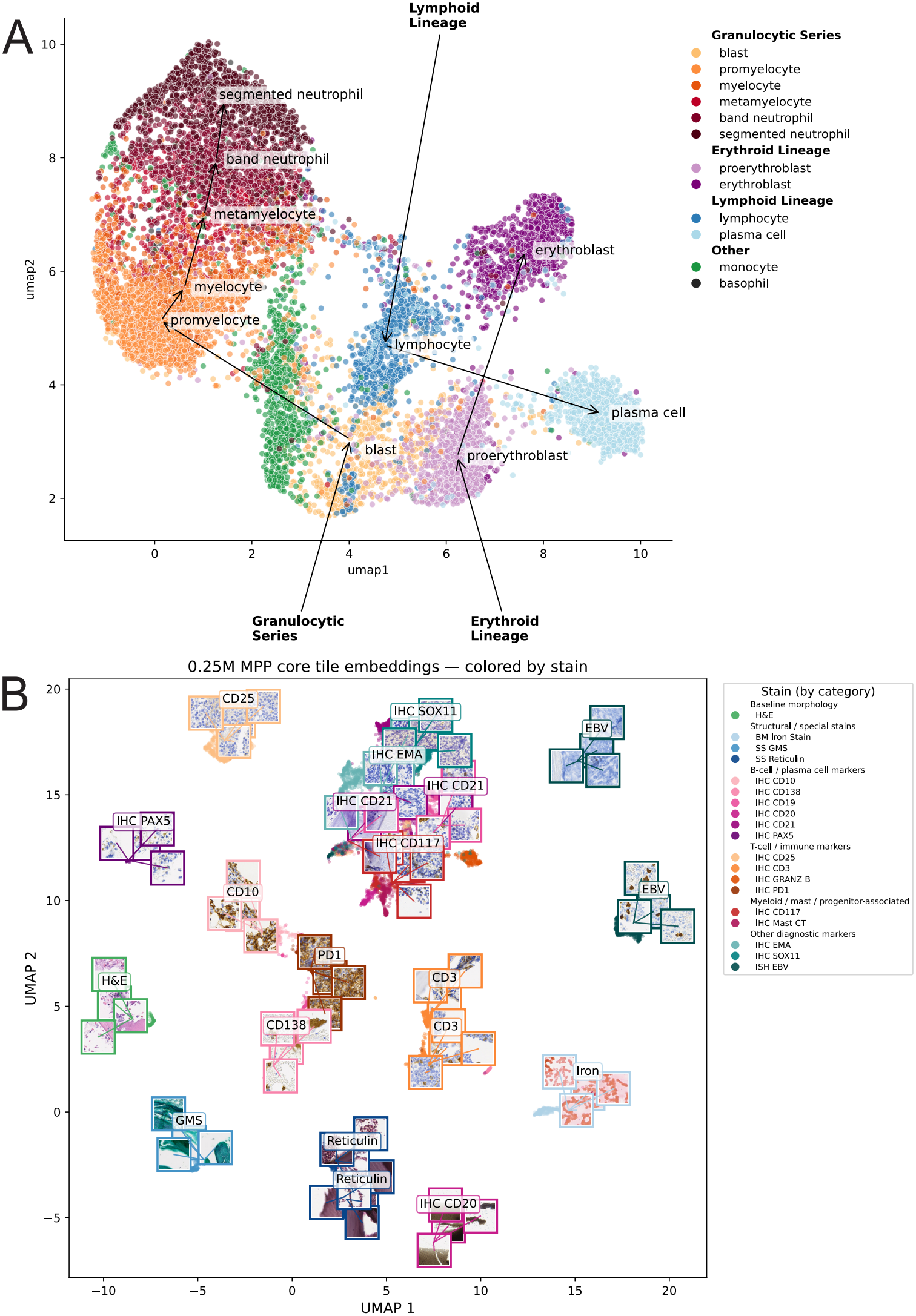
Uniform manifold approximation and projection (UMAP) visualization of DinoMORPH embeddings for bone marrow cells and cores. Two-dimensional UMAP projections of pretrained feature representations for A) Cells from the Matek et al. dataset ^28^. For cell types belonging to one of the three main lineages (lymphoid, erythroid, and granulocytic), the mean embedding of that cell type is indicated with an arrowhead. We exclude several cell types present in the dataset for visual clarity. B) Tiles from bone marrow core biopsies. Each point represents a tile at 0.25 microns per pixel (MPP) with thumbnail insets from each major cluster as determined by K-means. Points are colored by the stain type and legend shows stains grouped by category.

To qualitatively assess the structure of learned representations across a representative staining panel for core biopsies, we projected core tile embeddings at 0.25 *MPP* into two dimensions using UMAP. See Supplemental Table S4 for detailed description of stains. Figure 2 shows the embedding space exhibited clear separation by stain identity without any stain supervision during training, indicating that staining modality discrimination emerged as an intrinsic property of morphological encoding. Biologically related stain types clustered in coherent spatial proximity, immunophenotypically similar markers grouped together in a manner consistent with their shared cellular targets and lineage associations, while structurally distinct stain classes (reticulin, GMS) segregated into spatially isolated regions reflecting their divergent chromophore profiles. Within individual IHC clusters, sub-structure corresponding to antigen positivity was evident, with IHC stained positive tiles separating from their hematoxylin-only negative counterparts. These results demonstrate that the foundation model encodes stain-specific morphological information in a structured and biologically coherent manner, encoding not only stain identity but also antigen expression status, supporting its utility as a generalizable representation backbone for histopathological image analysis. Supplementary Figure S7 shows the corresponding core tile clusters.

#### Comparative Benchmarking of Foundation Model Backbones

Figure 3 summarizes results from our experiments across various tile encoder backbones and downstream tasks (see Supplementary Table S5 for raw data). Supplementary Figure S8 summarizes performance across tasks. For the differential and fibrosis tasks, where performance is reported as mean absolute error (MAE) or root mean squared error (RMSE), lower values indicate better model performance while higher values demonstrate superior model performance on the remaining tasks. For slide-level tasks involving bone marrow cores (CD138 IHC scoring, fibrosis grading, and cellularity estimation), DinoMORPH performed comparably to foundation models pretrained on solid tumor pathology images (UNI2, GigaPath, and Virchow2). On the CD138 IHC scoring task, performance differences among the leading backbones were modest, with DinoMORPH achieving a macro *F*_1_ of approximately 0.71. For fibrosis grading, DinoMORPH achieved the lowest *RMS E* of 0.49, compared to 0.52 for the best-performing comparator, Virchow2. For cellularity estimation, DinoMORPH achieved an *R*^2^ of 0.87, approaching that of UNI2 (*R*^2^ = 0.88). The comparable performance across these tasks suggests that features learned from solid tissue histopathology are also relevant to the assessment of bone marrow biopsy specimens.

**Figure 3.**
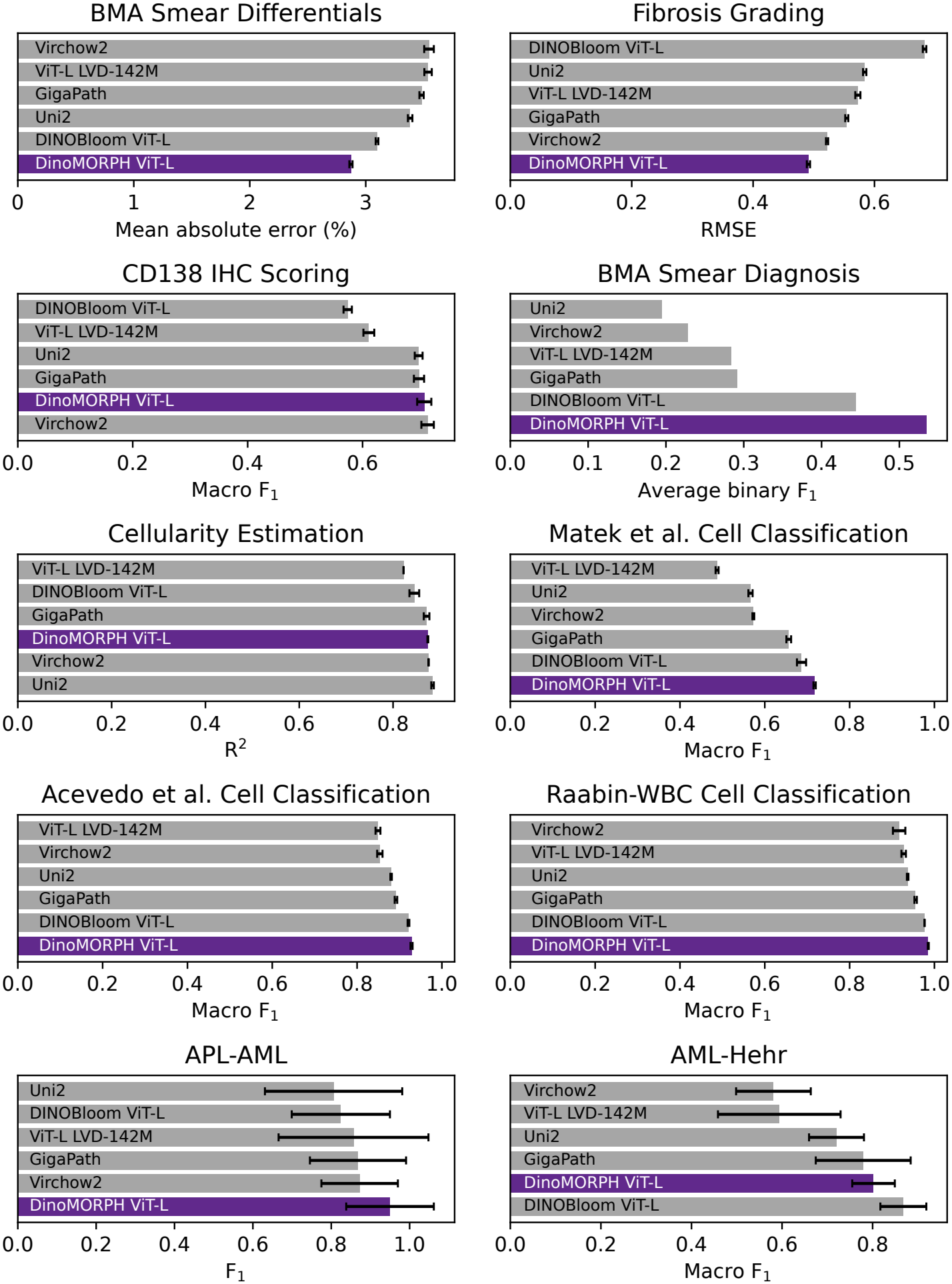
Aggregate performance comparison of our backbones with other foundation models on downstream tasks. See Supplementary Figure S9 for more details on the specific bone marrow aspirate (BMA) smear diagnosis sub-tasks. Virchow2 is from ^6^, Uni2 is from ^4^, GigaPath is from ^5^, DINOBloom is from ^8^, and ViT-L LVD-142M is from the original DINOv2^3^. The Matek et al., Acevedo et al., and Raabin-WBC datasets are from ^28^, ^27^, and ^26^, respectively. For model performance reported as mean absolute error (MAE) or root mean squared error (RMSE) (top row), lower values indicate better performance and for remaining tasks with *R*^2^ and *F*_1_ metrics higher values indicate better performance. Error bars for the acute promyelocytic leukemia versus other acute myeloid leukemia (APL-AML) and Helmholtz datasets indicate the standard deviation across the predefined 5-fold cross validation splits and across epochs for the remaining fixed-split tasks.

By contrast, DinoMORPH demonstrated a more pronounced advantage on tasks involving single-cell images. For BMA smear diagnosis, DinoMORPH achieved an average binary *F*_1_ of approximately 0.53, compared to 0.44 for the strongest comparator, DINOBloom. Supplementary Figure S9 shows per-diagnosis *F*_1_ scores (see Supplementary Table S6 for numerical results). When evaluating cytomorphologic features alone, model performance varied systematically by diagnosis in a pattern consistent with known clinical diagnostic difficulty. Diagnoses with distinctive morphologic features, such as AML and PCN, achieved the highest *F*_1_ scores, while morphologically challenging entities, including MDS and MPN, showed substantially lower performance across backbones. The strong performance on PCN likely reflects the distinctive morphology of plasma cells and their repeated presence across aspirate smears. For BMA smear differential counting, DinoMORPH achieved an *MAE* of approximately 2.9%, compared to 3.1% for DINOBloom. Across both smear-based tasks, DINOBloom demonstrated intermediate performance between DinoMORPH and the solid tissue foundation models, highlighting the importance of domain-specific pretraining for capturing cytomorphologic features. On external cell classification benchmarks, DinoMORPH demonstrated strong generalization across the Matek, Acevedo, and Raabin-WBC datasets ^26–28^. On the Matek dataset, DinoMORPH achieved the highest macro *F*_1_ of approximately 0.72, compared to 0.69 for DINOBloom. On the Acevedo and Raabin datasets, DinoMORPH remained competitive with DINOBloom, achieving macro *F*_1_ scores of approximately 0.93 and 0.99, respectively. Notably, Raabin and Matek were represented in DINOBloom’s pretraining corpus (with Acevedo held out), whereas all three were unseen during DinoMORPH pretraining.

MLP consistently matched or improved upon kNN performance across all three cell classification datasets, demonstrating the benefit of task-specific supervised learning on pretrained representations (Supplementary Figure S10). Nevertheless, the competitive performance of kNN, particularly for hematopathology-specific backbones, highlights the intrinsic discriminative quality of these representations without task-specific adaptation. Further, downsampling experiments on the Matek dataset revealed that a substantial proportion of full-dataset performance was retained using only 10% of the labeled training data (Supplementary Figure S11). Together, these findings underscore the representational quality afforded by domain-specific pretraining.

The benefits of hematopathology-specific pretraining also extended to external disease classification tasks. On the Hehr AML subtyping dataset, DinoMORPH achieved a macro *F*_1_ of approximately 0.80, outperforming all non-hematopathology-specific backbones and approaching the performance of DINOBloom (0.87). As with the external cell classification benchmarks, the Hehr dataset was represented in DINOBloom’s pretraining corpus. Supplementary Figure S12 shows the confusion matrix, and Supplementary Table S7 reports per-category scores. On the APL-AML dataset, which was unseen during pretraining by both hematopathology-specific backbones, DinoMORPH achieved the highest *F*_1_ of approximately 0.95, compared to 0.87 for the strongest comparators, Virchow2 and GigaPath, and 0.82 for DINOBloom. Together, these results support the transferability of DinoMORPH representations across independently collected cohorts and across both cell- and disease-level classification tasks.

Additionally, pretraining on either a curated or a randomly sampled 10M-tile subset yielded *F*_1_ scores comparable to those achieved using the full 188M-tile dataset across all three cell classification tasks (Supplementary Table S8). Notably, pretraining on a random sample containing approximately 5% of the full dataset yielded *F*_1_ scores within 0.01 of those achieved using the full dataset across all three tasks, without specialized curation.

#### Backbone capacity and data ablations

Backbone capacity was assessed across all ten downstream tasks using ViT-B, ViT-L, and ViT-G models pretrained on the mixed dataset. As shown in Figure 4, increasing backbone capacity from ViT-B to ViT-L consistently improved performance across all tasks, whereas further scaling to ViT-G yielded task-dependent improvements. ViT-L achieved the best performance on seven of the ten tasks and the best mean rank (1.3), followed by ViT-G (2.0) and ViT-B (2.7), suggesting that downstream performance does not scale monotonically with backbone capacity.

**Figure 4.**
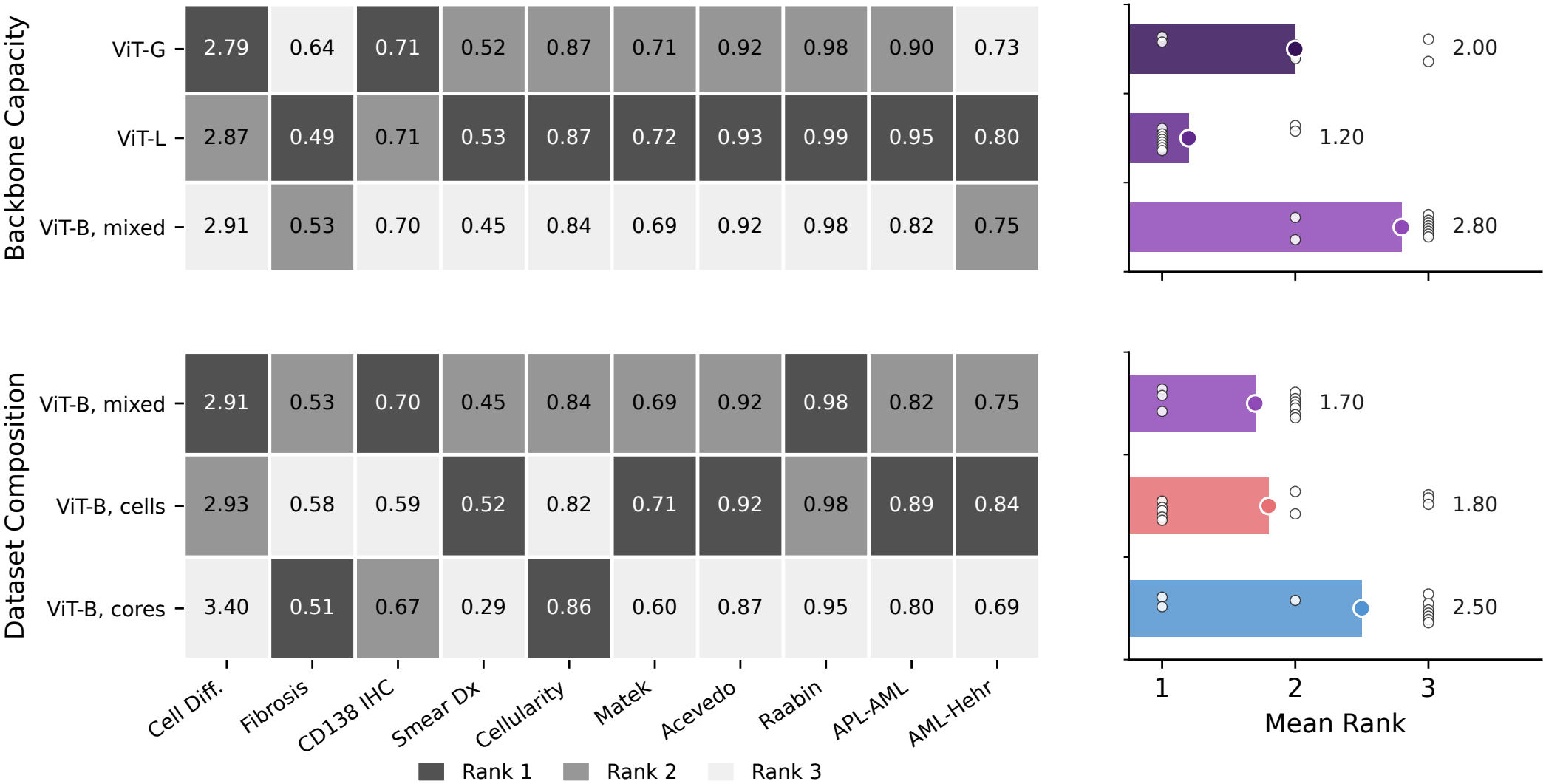
Effects of backbone capacity and pretraining data composition on downstream performance. A) Comparison of DinoMORPH ViT-B, ViT-L, and ViT-G pretrained on mixed core biopsy and cell images. B) Comparison of mixed, cells-only, and cores-only pretraining using the ViT-B backbone. Heatmap annotations indicate task-specific performance, with color intensity representing within-task performance rank among the three models in each ablation. Rankings are computed using unrounded performance. Right panels show individual task ranks and mean across all ten downstream tasks, with lower ranks indicating better performance. Detailed task-level performance and uncertainty estimates are provided in Supplementary Figure S13. ViT-B, ViT-L, and ViT-G denote the base, large, and giant vision transformer backbones, respectively.

To assess the effect of pretraining data composition, we trained ViT-B models using cores-only, cells-only, or a mixture per batch. Although the optimal pretraining composition varied across tasks, mixed-modality pretraining achieved the best mean rank (1.7), followed by cells-only (1.8) and cores only (2.5) pretraining. Notably, while modality-specific pretraining achieved the best performance on several individual tasks, the mixed model consistently ranked among the top two variants across all ten tasks. These results suggest that joint exposure to core and cell images during pretraining provides a favorable balance of performance across diverse downstream tasks. Due to the computational cost of pretraining larger architectures, this analysis was restricted to ViT-B. Supplementary Figure S13 shows detailed results of the ablations.

#### Multitask Learning Improves Bone Marrow Aspirate-Based Diagnosis

In our experiments examining the effects of contrastive loss, model architecture, and multitask training on bone marrow aspirate-based diagnosis, we found that the transformer model variant performed marginally better than the ABMIL model across tasks (mean *F*_1_ 0.60 vs 0.58), while multitask training improved mean diagnostic accuracy for both model types by nearly 10% (approximately 0.06 in *F*_1_, see Figure 5). Including a contrastive objective using NGS data was almost as effective as multitask training for the transformer model, but lead to a small decrease in mean performance for the ABMIL model, indicating that the benefits of contrastive training are model architecture-dependent. Including both contrastive and multitask objectives did not improve performance beyond multitask alone, on average.

**Figure 5.**
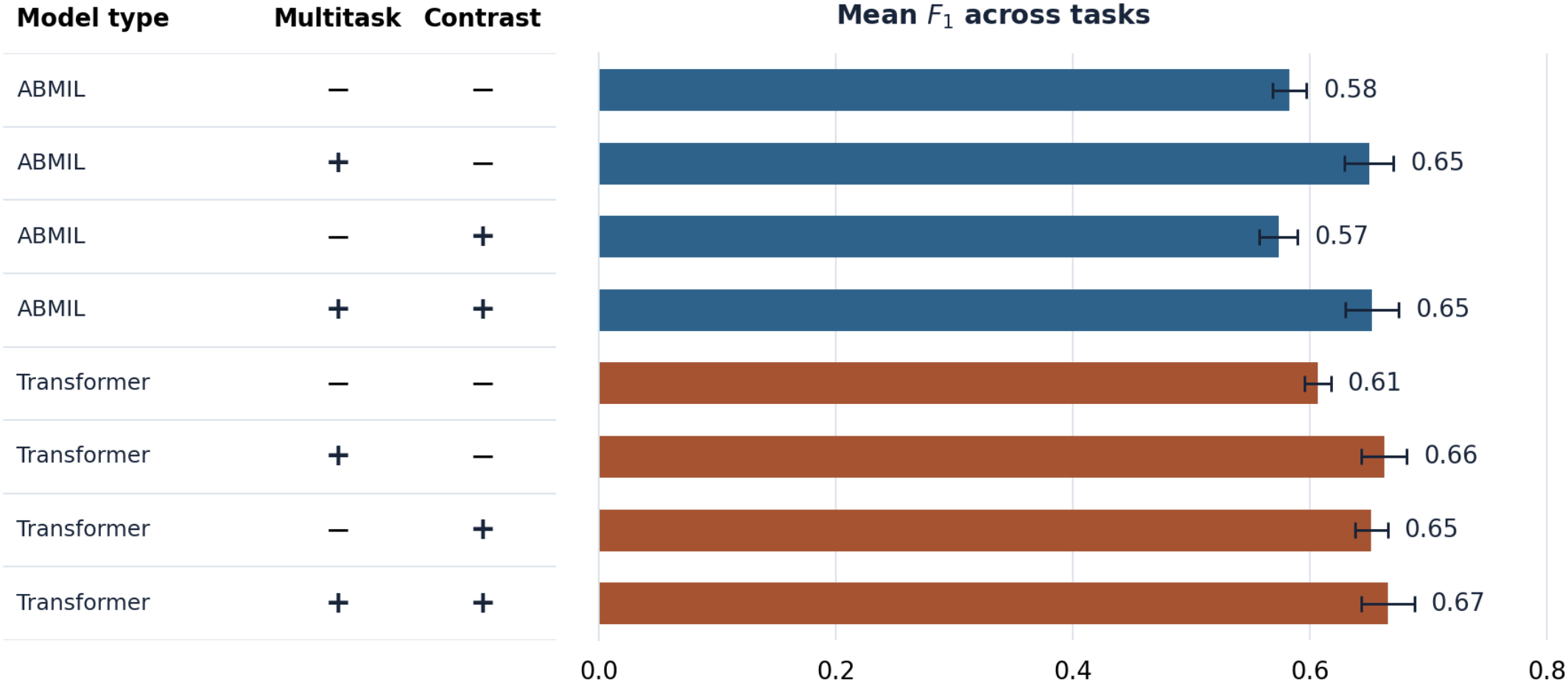
Mean *F*_1_ accuracy across tasks for model architectural variants, with and without multitask and contrastive learning. Error bars are mean standard deviation in *F*_1_ across tasks.

Accuracy varied substantially by task, with the highest performance found in the Helmholtz AML subtype prediction task (*F*_1_ over 0.80 for most combinations), while MDS and MPN detection remained challenging, with *F*_1_ less than 0.50 for most experiments. The benefit of multitask training was also unevenly distributed (Supplementary Figure S15). The AML subtyping, AML, and MDS tasks all demonstrated substantial performance gains under multitask training, suggesting that tasks with overlapping morphologies benefit most from shared representations.

#### Attention-Based Interpretation of Learned Features

To assess whether the models learned diagnostically relevant representations, we assessed the attention/attribute scores for a representative CD138 IHC-stained WSI. Following Cai et al. ^14^, our ABMIL model assigns an unbounded *attribute* score to each tile. A tile’s attribute score intuitively functions as a *signed* attention weight, where positive/negative scores indicate tiles that the model considers to be above/below average CD138 positivity respectively, while scores close to zero indicate tiles that are either near average CD138 positivity *or* uninformative due to a scarcity of cells. Attribute scores are demonstrated with yellow/green transparent overlays, respectively, with increasing opacity indicating the higher magnitude of the score demonstrated by the heatmap in Figure 6. The average WSI-level ground-truth score across our dataset is roughly 10% CD138+, therefore we expect tiles where the fraction of CD138+ cells is substantially above/below this to appear strongly yellow/green, respectively, unless the tile contains relatively few cells. By visual inspection, Figure 6 agrees with this expectation, where the darker yellow regions are denoted in regions of high plasma cell density, darker green is denoted in areas with prominent counter stain (blue), and areas with little yellow/green overlay have either little cellularity or an intermediate plasma cell density. Critically, despite the absence of any tile-level annotation, positive attribute scores (yellow) colocalized with CD138+ plasma cell infiltrates, while negative (green) scores were concentrated in high cellularity CD138- regions. This weakly supervised localization result confirms that the ABMIL framework recovers spatially meaningful instance-level evidence, and that the model’s quantitative predictions are grounded in the expected pathological reasoning.

**Figure 6.**
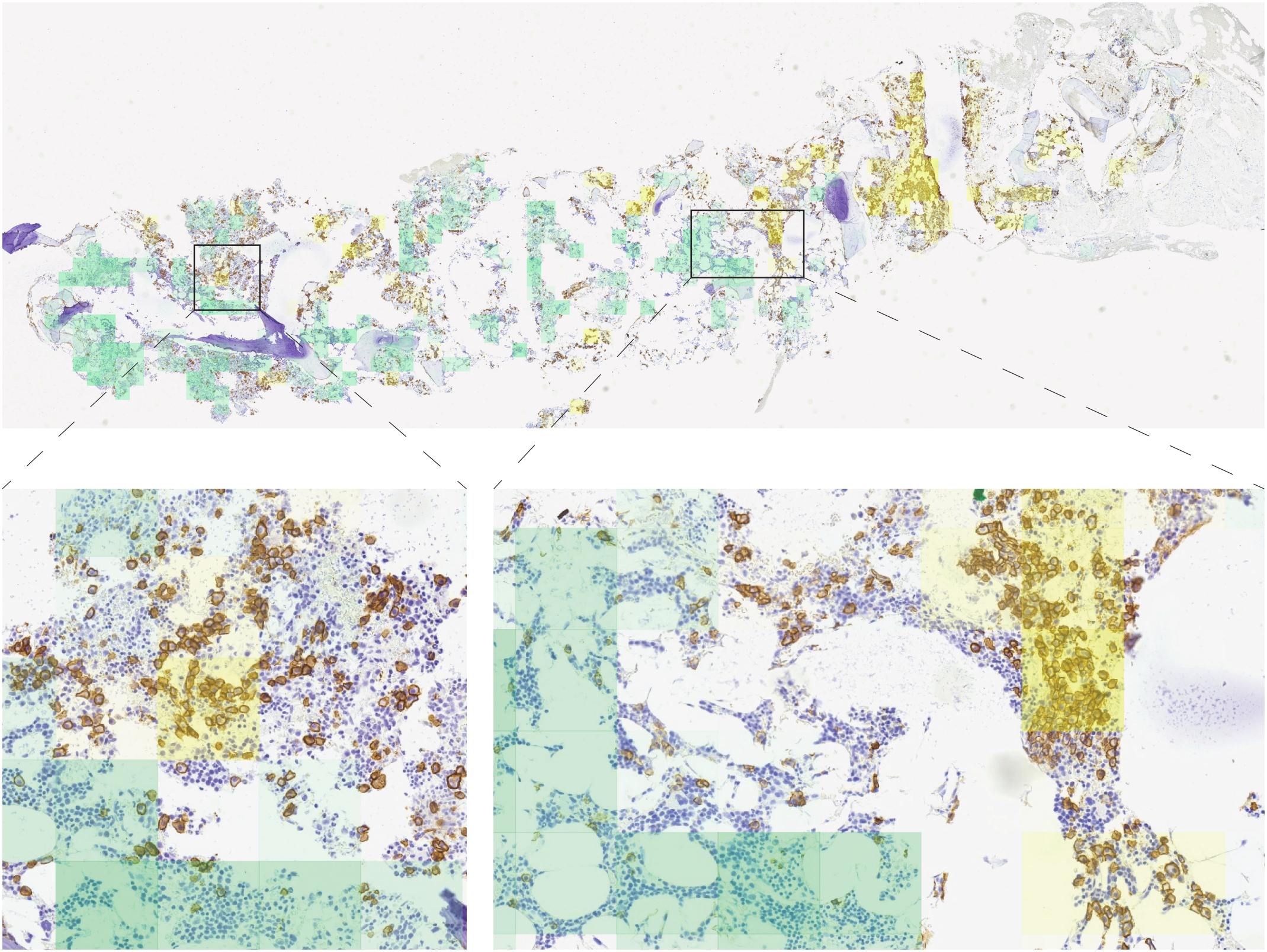
Heatmap of attention/attribute scores for the immunohistochemistry (IHC) task. Yellow/green overlays show tiles that the model judges as above/below average CD138 positivity, respectively. Tiles with little to no overlay are judged by the model as either being near average CD138 positivity or being uninformative, e.g. background, debris, or too few cells to contribute meaningfully to the whole slide image (WSI)-averaged CD138 positivity.

In addition, we explored the cellular attention preferences of sub-models trained for each diagnostic category in our smear diagnosis task (Supplementary Figure S16). We note that elevated instance-level attention may reflect either a diagnostic or exclusionary feature relative to the slide-level label. Across the validation population, the PCN model assigned markedly elevated mean per-cell attention to predicted plasma cells, consistent with the diagnostic relevance of plasma cell burden in plasma cell neoplasms. Similarly, the MPN model assigned elevated attention to predicted basophils, a population of clinical relevance particularly in chronic myeloid leukemia ^31^. Other attention patterns were less readily interpretable, including elevated attention to predicted hairy cells by the CLL model, eosinophils by the AML model, and plasma cells by the Normal model. Given the one-versus-rest formulation of the task, these patterns may reflect morphological features relevant to distinguishing the target diagnosis from diagnostically overlapping conditions in the negative class, although their specific roles remain unclear. To further contextualize these findings, we examined cell-type attention enrichment within validation cases with the ground-truth diagnosis corresponding to each sub-model, accounting for the relative abundance of each predicted cell type within the sampled bag (Figure 7). Across diagnosis-matched cases, models exhibited preferential attention to cellular populations consistent with expected morphology, including blasts in AML, lymphocytes in CLL, neutrophils in MDS, basophils in MPN, and plasma cells in PCN. These analyses reveal several attention patterns consistent with established disease-associated morphology, alongside associations whose biological significance remains unclear. Because this analysis relies on predicted cell types and subsampled cellular populations from the WSI, we consider these findings exploratory rather than direct evidence of clinically meaningful diagnostic reasoning.

**Figure 7.**
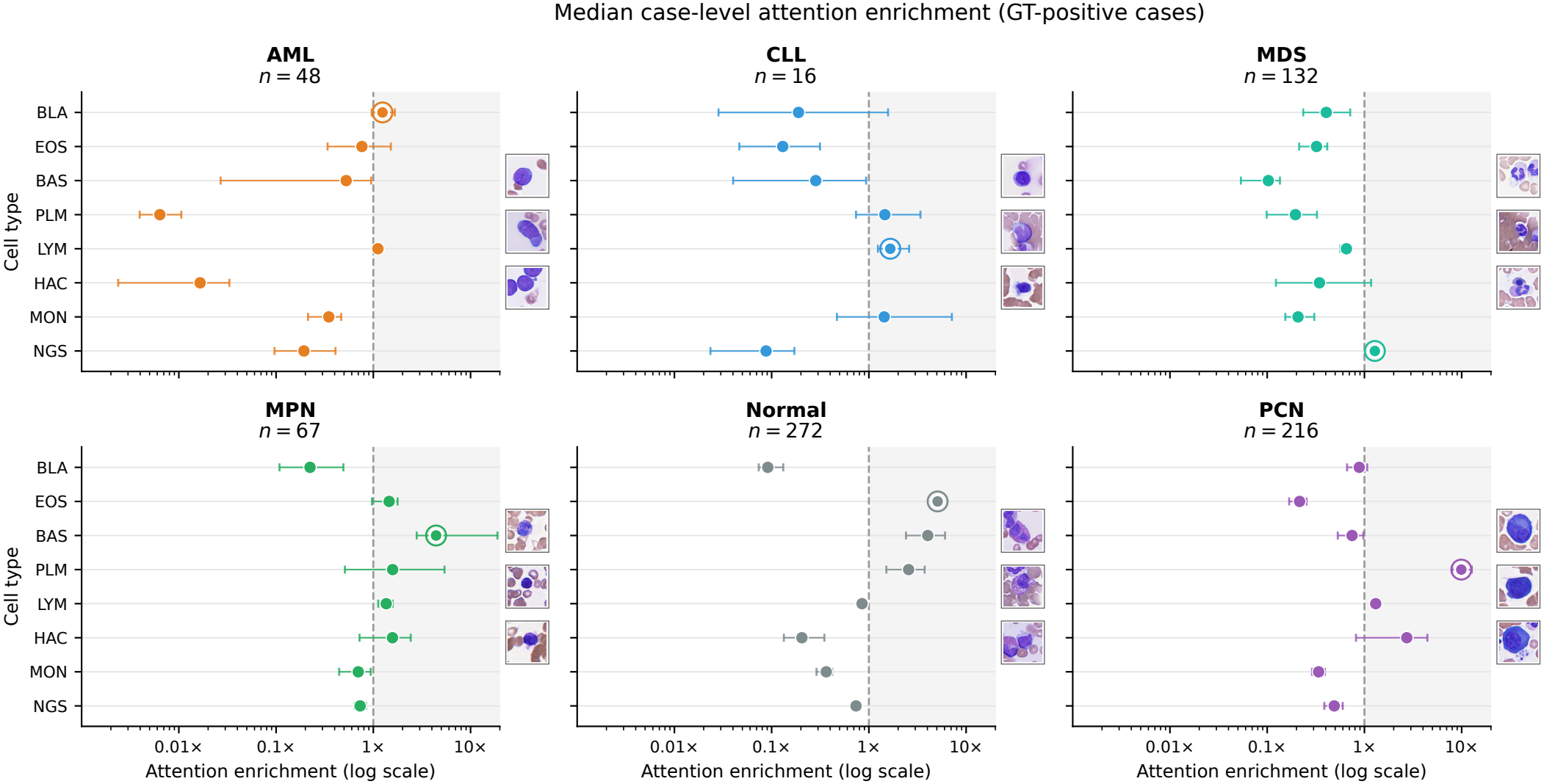
Cell-type attention enrichment in diagnosis-matched validation cases. For each diagnosis sub-model, attention enrichment was calculated as the proportion of total attention assigned to each predicted cell type relative to its proportional abundance within the sampled bag. Values represent median case-level enrichment across validation cases with the corresponding ground-truth diagnosis. Enrichment values above and below 1 indicate preferential and reduced attention, respectively, while a value of 1 indicates attention proportional to cell-type abundance. Insets show examples of highly attended cells from the type exhibiting the highest attention enrichment for each model. BAS-basophil, BLA-blast, EOS-eosinophil, HAC-hairy cell, IMG-immature granulocyte, LYM-lymphocyte, MON-monocyte, NGS-segmented neutrophil, PLM-plasma cell.

## Discussion

We demonstrate the first hematopathology-focused foundation model that combines cell images with bone marrow core biopsies, trained on a diverse collection of WSIs comprising multiple specimens and stain types, capable of high performance on both slide and single cell-level tasks. DinoMORPH achieves competitive slide-level performance while simultaneously outperforming state-of-the-art pathology foundation models on cell-level evaluation using the same backbone, demonstrating that domain-specific hematopathology pretraining does not hinder general slide-level utility, but instead extends the representational range of the model to encompass the heterogeneous demands of hematopathology workflows. We hypothesize that the complementary spatial scales of core and cell tiles encourage the model to learn richer, multi-resolution representations that generalize across both evaluation settings, with neither tile type alone providing sufficient diversity to match the regularization benefit of mixed pretraining.

Performance differences among strong pathology foundation models narrow on slide-level hematopathology tasks dominated by broad architectural or staining patterns, a convergence that likely reflects the transferability of visual features acquired during large-scale H&E pretraining as evident by the attenuated performance on the cellularity task. However, this apparent plateau should not be mistaken for a true performance ceiling. For several clinically relevant tasks, including fibrosis grading, reference labels carry significant intrinsic noise arising from semi-quantitative expert assessment and inter-observer variability. For example, reference fibrosis grades derived from pathologist scoring of reticulin stains carry inherent subjectivity particularly at the MF-1/MF-2 boundary ^19 32^. Under such conditions, downstream performance is bounded not only by representation quality but also by label uncertainty, which compresses differences among otherwise discriminative encoders. Tasks dependent on granular cytomorphology, rare diagnostically informative cells, or disease-specific morphologic patterns provide a clearer signal of the benefit of domain specific hematopathology pretraining. Most existing pathology foundation models developed primarily on solid tumor H&E tissue are poorly aligned with the cytologic and staining diversity of hematopathology. While tasks anchored in broad tissue architecture may be solvable by any sufficiently general encoder, cell-level tasks including classification of rare populations and recognition of dysplastic states expose the representational gaps that general-purpose pretraining leaves behind. Notably, our models are competitive with DINOBloom on cell classification, particularly on the challenging Matek dataset which is out-of-domain for our models but made up more than 40% of DINOBloom’s pretraining data. We attribute this increase in performance to the large number of single-leukocyte images our models saw during pretraining, which enabled them to produce more discriminative and informative representations. We emphasize that while our model demonstrates strong performance across tasks, it is intended to serve as an assistive diagnostic tool rather than a standalone diagnostic platform. Final clinical decisions remain strictly dependent on expert pathologist interpretation alongside multi-modal clinical findings.

The prevailing assumption that scale is the dominant lever for improved foundation model performance warrants careful review in the current state of computational pathology. Although DINOv2 provides a powerful framework for visual representation learning, general domain pretraining does not explicitly encode information central to hematopathology e.g. variation across stain preparations, composition at multiple magnifications, and the hierarchical organization of hematopoietic tissue. Our results are consistent with this gap, as domain matched models showed the greatest gains on tasks where morphologic signal was visually distinctive, while diagnostically ambiguous tasks remained challenging for all models. Our data curation efforts indicate that the K-means clustering strategy contributed little additional benefit beyond scale reduction alone. This may reflect the diversity already present in hematopathology WSIs: given the relatively constrained visual domain compared with natural images, a sufficiently large random sample may adequately cover the morphological variation needed for robust representation learning, thereby reducing the value of deliberate curation. These findings suggest that future progress may depend less on accumulating additional slides and more on aligning pretraining strategies with the structure of the diagnostic problem. Domain-specific inductive biases during pretraining including stain and magnification aware augmentation in addition to spatial alignment across image scales may offer a more tractable path toward generalizable diagnostic representations than magnitude of data alone.

One limitation of this work is that slide-level evaluations were predominantly performed on internal data from the same source as pretraining, acquired at a single institution using a single scanner. Consequently, DinoMORPH’s robustness to domain shifts, including scanner hardware and staining protocols, remains to be fully established. While the performance of our models on external cytomorphology datasets suggests some degree of generalizability, incorporating both multi-institution and multi-scanner cohorts into the pretraining corpus remains a priority for future work. Although our dataset comprises on the order of 10^7^-10^8^ tiles, it is less diverse at the slide-level than some prior pathology foundation model corpora assembled from multi-source WSI collections. We therefore interpret downstream performance as reflecting both model architecture and alignment between each model’s pretraining distribution and the evaluation tasks. At the slide-level, the dominant paradigm of tile-level encoding followed by MIL aggregation has proven effective, albeit with inherent limitations. Tile encoders are trained without awareness of spatial context, cellular neighborhoods, or the global tissue architecture that pathologists integrate holistically during diagnosis. Aggregation modules must therefore recover slide-level structure from a bag of contextually independent embeddings, a task that becomes increasingly difficult for diagnostically subtle entities where signal is distributed, sparse, or dependent on relational patterns across the slide. Emerging slide-level foundation models such as CONCH ^33^ and TITAN ^23^, as well as architectural advances in dense visual representation learning ^34^, offer an alternative by encoding entire slides or large tissue regions as unified representations, preserving the spatial and compositional context that tile-based approaches cannot capture. For hematopathology in particular, where diagnostic reasoning often depends on the global distribution of cell populations, the ratio of architectural compartments, or the presence of rare cells in context, slide-level encoders may capture features that are structurally inaccessible to even the strongest tile encoder. A natural future direction is to evaluate whether domain-specific hematopathology pretraining applied with a slide encoder approach compounds the gains observed here, and whether the integrative reasoning that contrastive multitask learning begins to approximate at the tile-level can be more fully realized when the model has access to the full spatial context of the slide.

## Author Contributions

B.D.O., D.P.N., N.C.S, and R.S.O. conceived the project and reviewed the final draft. A.E.R., M.J.M., L.M.Z., P.E., J.D., and B.D.O. pre-trained the backbones. A.A., T.I.G., T.M.H., J.R.J., K.H.K., P.L., M.P.M., R.R.M., K.A.M., R.S.O., J.L.P., A.V.R., A.S., K.J.S., M.C.W., R.C.S., and D.P.N. provided clinical and morphologic annotations. K.K., K.K., K.S., A.B., J.S., and K.P. performed slide scanning and quality control. A.E.R., M.J.M., L.M.Z., P.E., J.D., and B.D.O. designed and executed downstream evaluations. A.E.R., M.J.M., and B.D.O. wrote the manuscript.

## Ethics Approval and Consent to Participate

This retrospective study was reviewed and designated as exempt by the University of Utah Institutional Review Board (IRB_00077285).

## Use of generative AI and AI-assisted technologies

During the preparation of this work the authors used Claude Sonnet 4.6 and GPT5.4 in order to edit sections for length and clarity. The authors reviewed and edited the content as needed and take full responsibility for the content of the published article.

## Acknowledgements

We thank the ARUP Institute for Research and Innovation and the ARUP Digital Imaging Center for support of this project. We also gratefully acknowledge NVIDIA for time on high-performance compute clusters in early phase experiments.

