## Supplementary Information for "DinoMORPH: A Hematopathology Foundation Model Trained on over 30,000 Diverse Whole Slide Images"

This document contains supplementary methods, tables, and figures supporting the main manuscript. Citation numbers refer to the main manuscript reference list.

#### 1 Supplementary Methods

##### 1.1 Cell Patch Extraction

**Region Finder Model.** In order to find good regions for cell detection, a binary classifier model was trained on a dataset of tiles labeled as suitable cellular density (non-empty), or empty/sparse. The model used ConvNeXt base weights trained on a frozen ImageNet-1K backbone with a small MLP head with a final dimension of 128, GELU activations between layers, and a final sigmoid function with one output class for binary “good tile” probability. At inference, 20% of the height and 10% of the width is cropped per WSI to eliminate edge artifacts. Within the cropped region, a grid of tiles at size 256 x 256 are generated at pyramid level 0 with a predefined overlap ratio and tiles whose predicted probability exceeds a certain threshold are saved for single-cell detection. See Figure S1 for validation metrics from training run.

**Cell Finder Model.** Our single cell object detection model was trained using torchvision’s FasterR-CNN implementation, using a ConvNeXt base backbone pre-trained on ImageNet-1K, wrapped in a feature pyramid network (FPN) to expose levels P2-P4. The region proposal network (RPN) used custom anchors at scales: 16, 32, 64, 100 pixels with aspect ratios: 0.5, 1.0, 2.0 to favor small objects on the 256x256 input tiles. Feature extraction was accomplished with Multi-Scale ROIAlign pooling on the P2 map (7x7 regions, sampling ratio = 2). Tiles were annotated with bounding boxes in LabelStudio, and annotated boxes were converted to axis aligned XYXY boxes in pixel space on the 256x256 regions. At inference, the head applies non-maximum suppression with IoU 0.3 and up to eight cell detections are retained per input tile. See Figures S2 and S3 for validation metrics and representative model predictions from the training run.

##### 1.2 Core Tile Extraction

**Crop Control Specimen.** Liver control tissue is cropped by a process which takes a thumbnail image of a core WSI which is HSV filtered to generate a binary mask of the detected contours and scores them by rectangularity (which favors the control over the core section). A crop line is returned at the top of the rectangular contour's bounding box, and the y-coordinate above is returned so that the WSI image can be cropped prior to object detection.

**Core Finder Model.** Our CoreFinder model implements Faster R-CNN for the detection of core tissue on a full-slide thumbnail at level 4. We used the same ConvNeXt base weights used for the region finder and cell detector model. Custom anchors at scales 50, 64, 128, and 256 pixels were used at aspect ratios: 0.5, 1.0, 2.0. ROIAlign on P2 was used similarly and up to 8 detections per image were allowed after NMS. See Figures S4 and S5 for validation metrics and representative model predictions from the training run.

**Recursive Tiling.** During inference, a macro version of the full slide at level 4 is resized to 224 x 224, where a bounding box is predicted and then scaled back to 0.25 microns per pixel (MPP) to yield global core boxes. To restrict downstream tile extraction to tissue-rich areas, we performed a coarse-to-fine search over the slide interior using recursive subdivision. Starting from a low-resolution pyramid level of the image (10.0 MPP), each candidate region was partitioned into a grid of subregions (step size equal to one quarter of the sum of the parent width and height) where subregions smaller than 100 pixels were discarded. Each remaining subregion was retained for further analysis only if it overlapped the union of core bounding boxes by at least 2% of its area, thereby excluding most off-core glass. Tissue content was assessed using normalized RGB histogram entropy where subregions with entropy below a level-dependent threshold were classified as background and skipped. Non-background subregions were recorded, and the search was recursively repeated at progressively higher resolution (decreasing pyramid level) until a predefined minimum search level was reached.

#### 1.3 Contrastive and Multitask Training for Diagnosis Prediction

**Training framework.** Our contrastive and multi-task training experiments used a unified model architecture capable of processing multiple datasets with independent MLP task heads and loss functions, shown in Figure S14. Both the ABMIL and transformer models produce a single aggregate vector representation of the set of cell images, and contrastive and supervised classification objectives use this representation as input and produce a task-specific prediction as output. For instance, the AML task head uses the aggregate vector as input and produces a single prediction score, while for the NGS contrastive task, the output is a vector of size that matches the embeddings vector from the NGS data (256). During training, samples are selected uniformly across tasks, and loss computed using a task-specific loss function. For contrastive training the symmetric InfoNCE loss function was used. For multi-task training, separate datasets were used for each diagnosis, and binary cross entropy was used for each. For AML subtyping, the standard multiclass cross-entropy loss function was used.

We trained with a batch size of 256 per GPU for 100 total epochs, using a linear learning rate warmup to a maximum of $2.5 \times 10^{-4}$ followed by cosine decay. The number of cell representations per case was 512; if fewer than 512 representations were available they were resampled uniformly to bring the total to 512. Parameters were updated with the AdamW optimizer with a weight decay of 0.01. Training was performed on two Nvidia L40S GPUs.

For in house data, we used a temporal split to remove the possibility that the same case data was used for training and validation. Cases seen in 2019–2023 were used for training, while cases from 2024 were used for testing. For the external AML subtyping dataset, we selected cases uniformly for training vs testing.

During each step of training, samples are selected with uniform probability across all active tasks, including the contrastive loss if active. Cell representations for all samples are processed through the aggregation head (ABMIL or Transformer) to generate a sample-level representation. For each active task, we then collect all samples associated with the task and perform a forward pass through the appropriate task head, loss computation using the appropriate loss function (either binary or standard cross-entropy loss), followed by backpropagation through the entire model. With this approach, there is no requirement for sample overlap between tasks or with the contrastive objective, and contrastive conditioning of the latent space may still improve performance even if the contrastive and supervised datasets are fully disjoint.

**Slide encoder architectures.** The ABMIL model was an unmodified Attention-Based Multiple-Instance Learning model as described by[13]. We attach a two-layer MLP with GeLU activations upstream of the attention layers and use a hidden dimension of 384 for the attention model.

The Transformer model was a transformer encoder stack as implemented in PyTorch (v2.7.1). We used a model dimension of 384 with 6 attention heads, an MLP ratio of 2, and 6 layers. No positional encoding was used. A learnable class (CLS) token was prepended as the first token, and we utilized the embedding associated with this token as model output.

**NGS feature encoding.** NGS data were represented using a binary gene-level encoding per case. Data were obtained from the ARUP Myeloid Malignancies by NGS test, which includes 59 genes. As part of routine clinical operations, cases were reviewed to identify variants of clinical significance. We recorded the presence or absence of variants with “strong clinical significance” (Tier 1) for each gene in the panel, and converted this into a bitstring of length 59. A value of 1 was used to signify the presence of one or more Tier 1 variants in the gene, otherwise 0 was used. Data were available for 1,891 clinical cases.

**Task level performance.** Task-level performance is shown in Figure S15. Including a contrastive objective was frequently harmful when used with the ABMIL encoder architecture, but was neutral or beneficial with the transformer encoder. Multi-task training improved prediction accuracy the most for the Helmholtz AML subtyping task, but was beneficial in almost every case.

#### 1.4 Data Curation

Clustering was performed using four-level hierarchical k-means with k-means++ initialization, squared L2 distance, 50 Lloyd iterations and cluster counts of 1M, 100K, 10k, and 1k per level. In levels 2–4, 9 resampling steps (10 total steps) with random per-cluster sampling were used to refine centroids (no resampling in level 1). From the resulting hierarchy, we selected the tiles for the various datasets (10M, 1M, 100k) by balanced sampling with random leaf selection to re-weight the distribution toward approximate uniformity in the embedding space. This implementation closely followed the ssl-data-curation GitHub repository[12].

### 2 Supplementary Figures

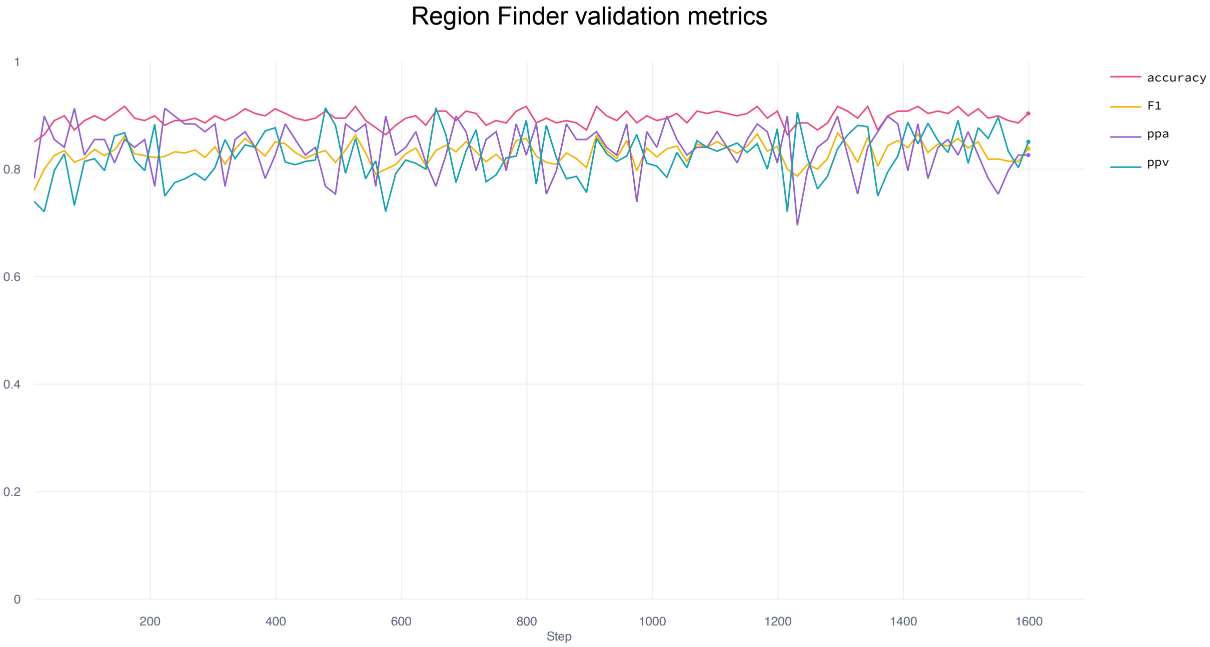


Figure S1: **Region Finder model validation metrics during training.** Validation $F_1$, precision (ppv), and sensitivity (ppa) are shown across training steps.

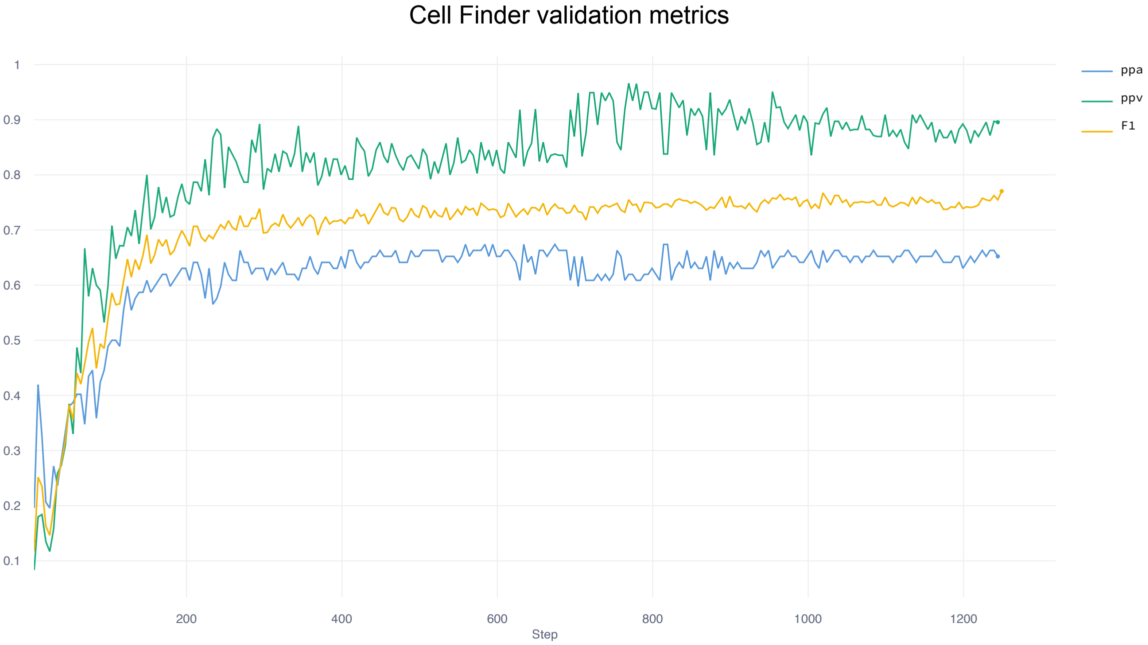


Figure S2: **Cell Finder model validation metrics during training.** Validation $F_1$, precision (ppv), and sensitivity (ppa) are shown across training steps.

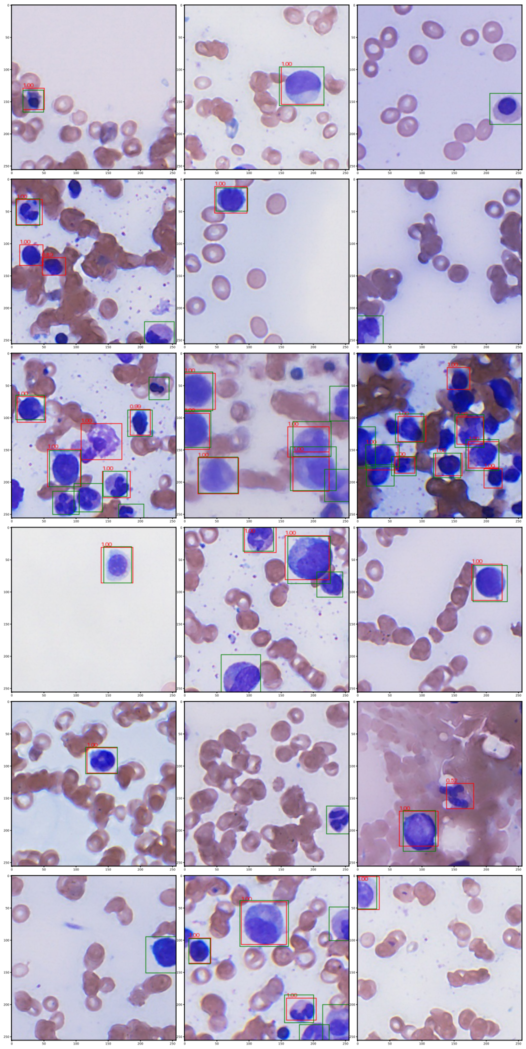


Figure S3: **Cell Finder validation images with detection outputs.** Example images from the validation set with ground truth boxes (green) and bounding boxes predicted by the model (red) overlaid.

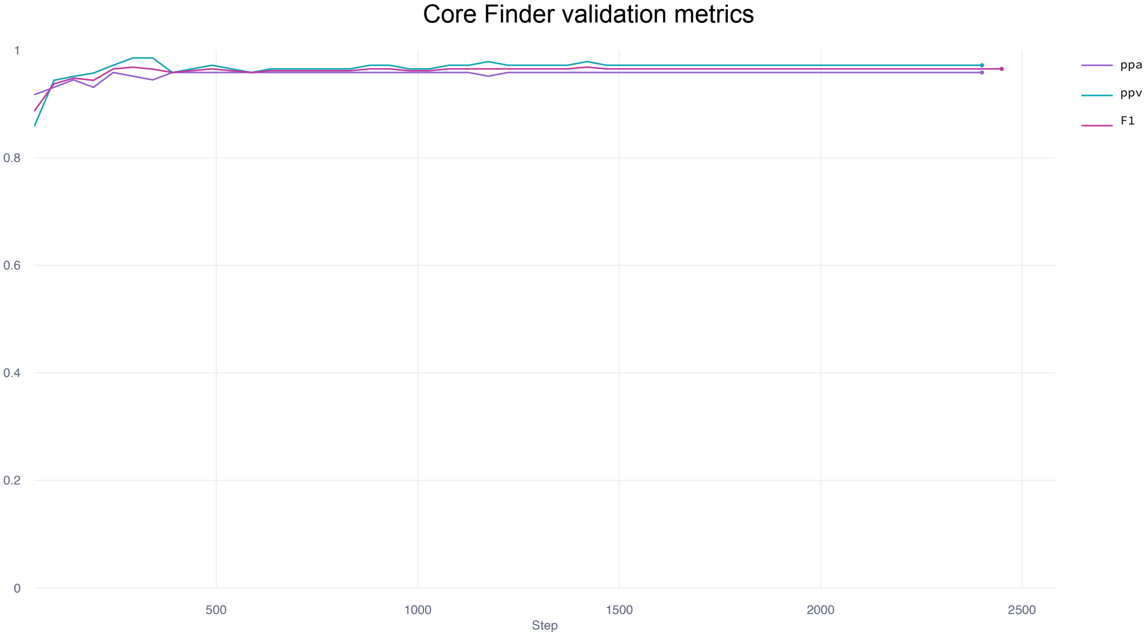


Figure S4: **Core Finder model validation metrics during training.** Validation $F_1$, precision (ppv), and sensitivity (ppa) are shown across training steps.

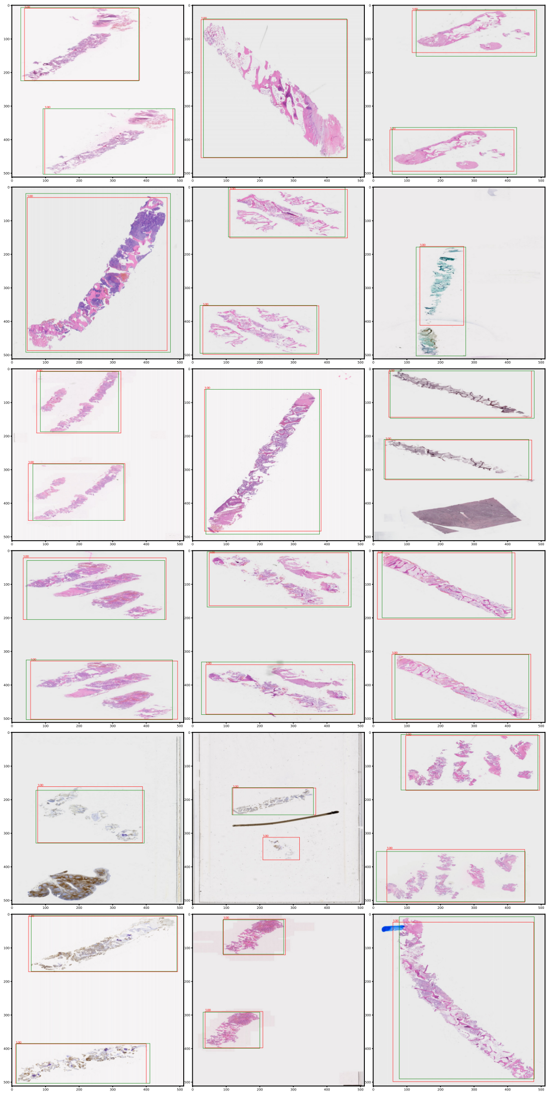


Figure S5: **Core Finder validation images with detection outputs.** Example images from the validation set with ground truth boxes (green) and bounding boxes predicted by the model (red) overlaid.

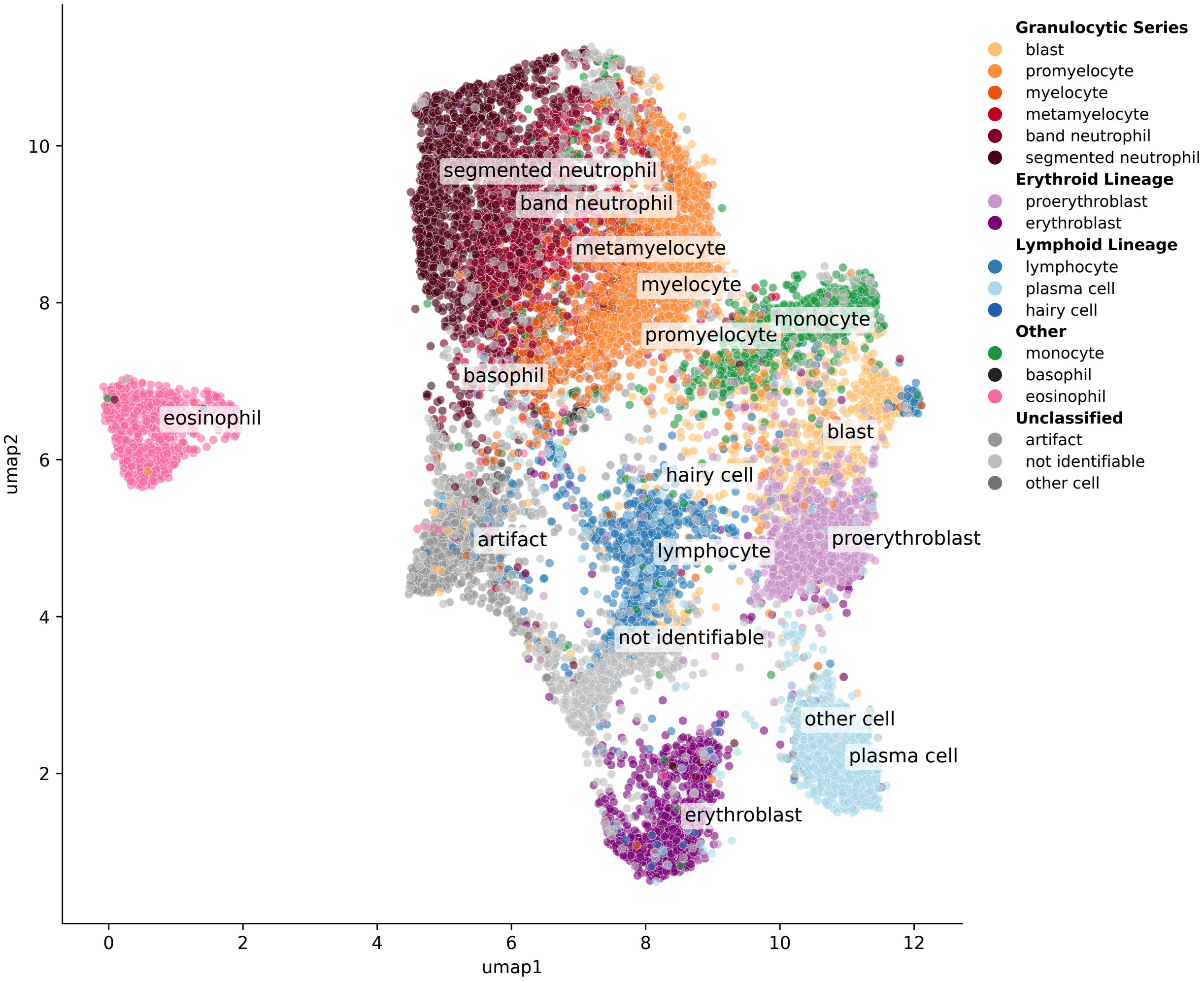


Figure S6: **UMAP visualization of single-cell embeddings across all annotated cell categories.** Each point represents an individual cell, colored by its annotated cell type and grouped by hematopoietic lineage where applicable.

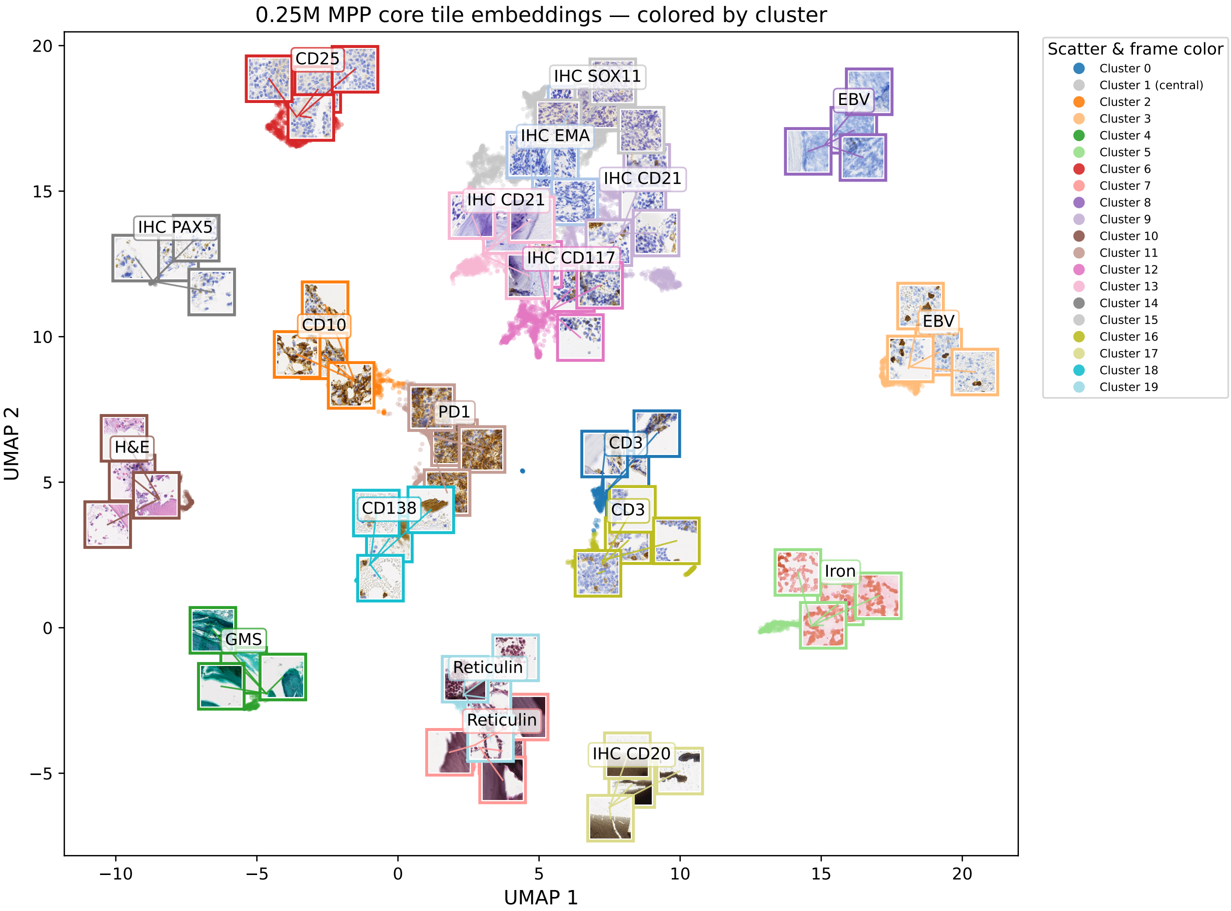


Figure S7: **UMAP of our backbone's latent representations of core tiles colored by cluster.** Each point represents a tile at 0.25 MPP with thumbnail insets from each major cluster as determined by Kmeans. Points are colored by the stain type and legend shows stains grouped by category.

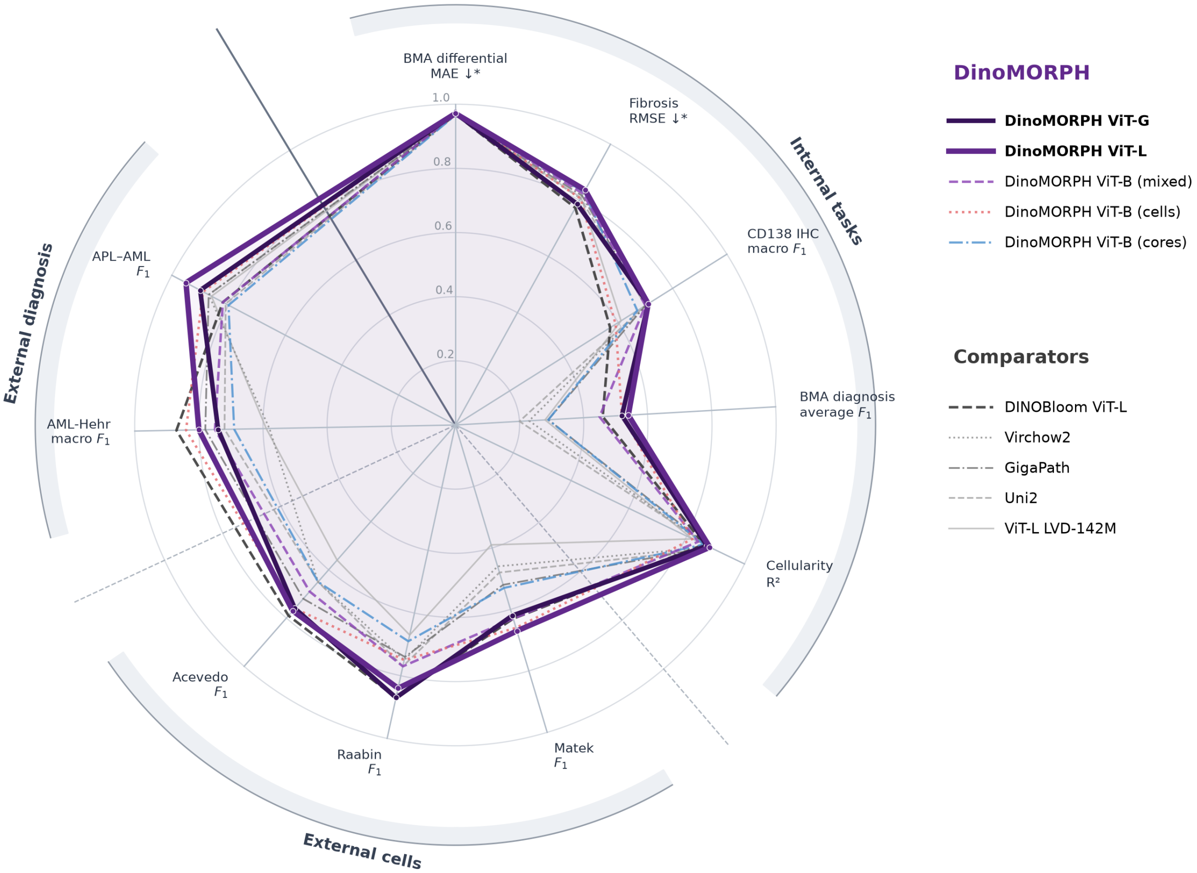


Figure S8: **DinoMORPH performance across hematopathology evaluation tasks.** Reported mean performance is shown for ten models across internal tasks, external cell classification, and external diagnosis. DinoMORPH models are shown in blue and teal, and comparators in gray. Shaded sectors indicate tissue-based tasks; unshaded sectors indicate cell- or smear-based tasks. Larger radial values indicate better performance. $F_1$ and $R^2$ values are shown without rescaling. *Differential-count MAE and fibrosis RMSE are converted to higher-is-better scores as $1 - \text{MAE}/100$ and $1 - \text{RMSE}/3$, respectively. MAE is expressed in percentage points, and fibrosis is evaluated on a 0–3 grading scale; zero error therefore corresponds to 1. Standard deviations are not shown.

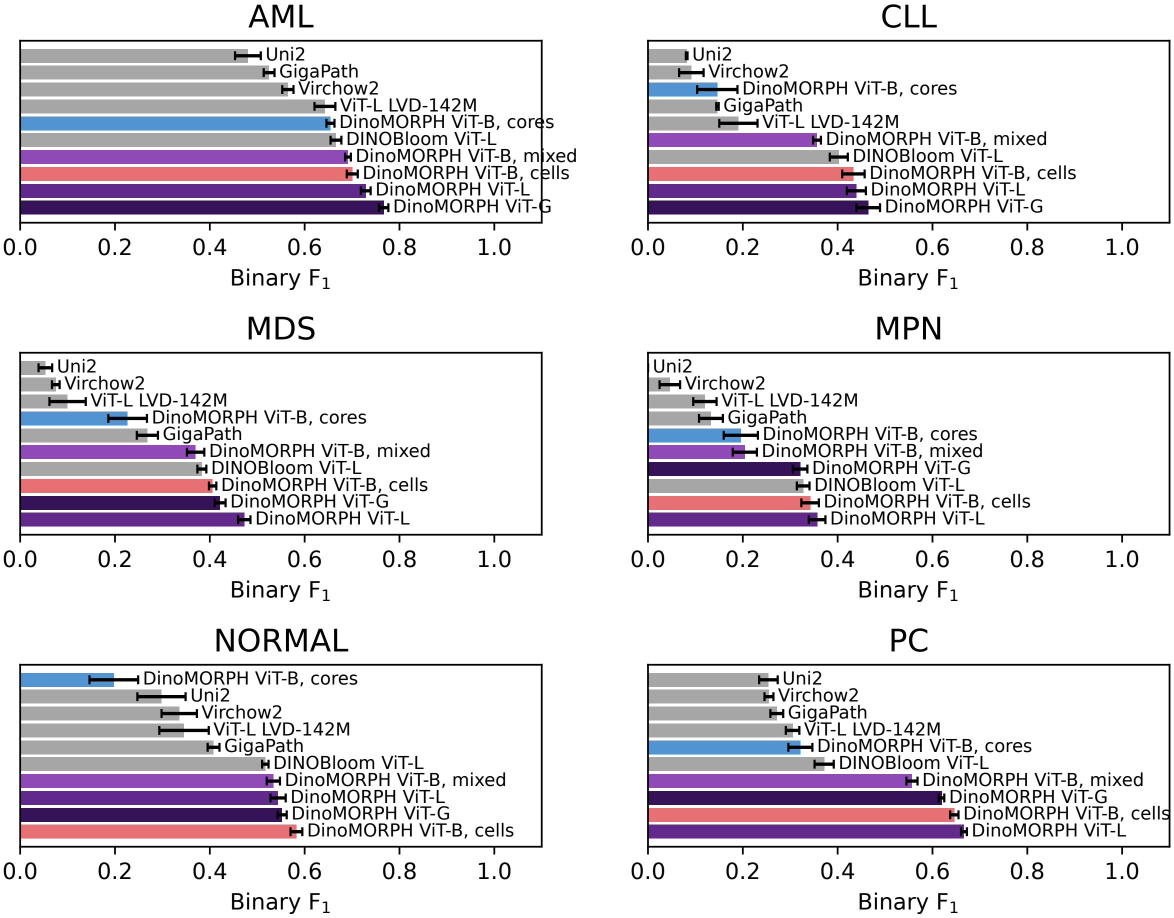


Figure S9: $F_1$ **scores for the BMA smear diagnosis sub-tasks.** Using an ABMIL model, a binary classifier is trained to predict each of the listed diagnoses with the per-model performance reported as $F_1$.

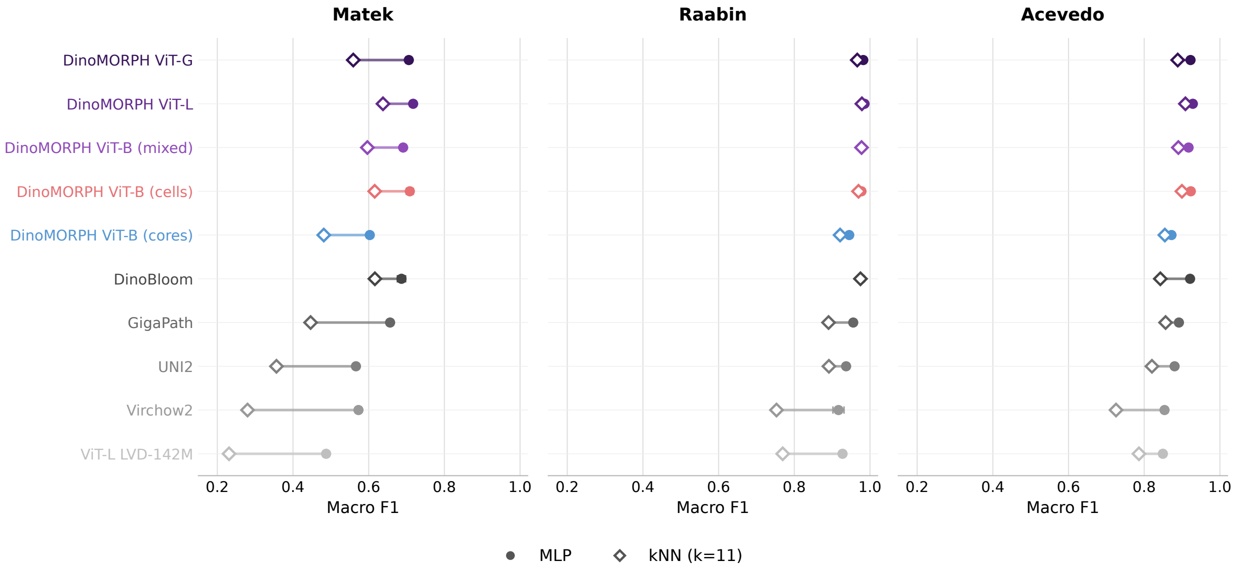


Figure S10: **Comparison of non-parametric and learned classification performance across cell classification datasets.** Macro $F_1$ scores obtained using k-nearest neighbor classification (kNN, $k = 11$; open diamonds) and trained MLP classifiers (filled circles) are shown for each backbone across the Matek, Raabin, and Acevedo datasets. Horizontal lines connect the two evaluation strategies for each backbone, with error bars indicating the standard deviation of MLP performance.

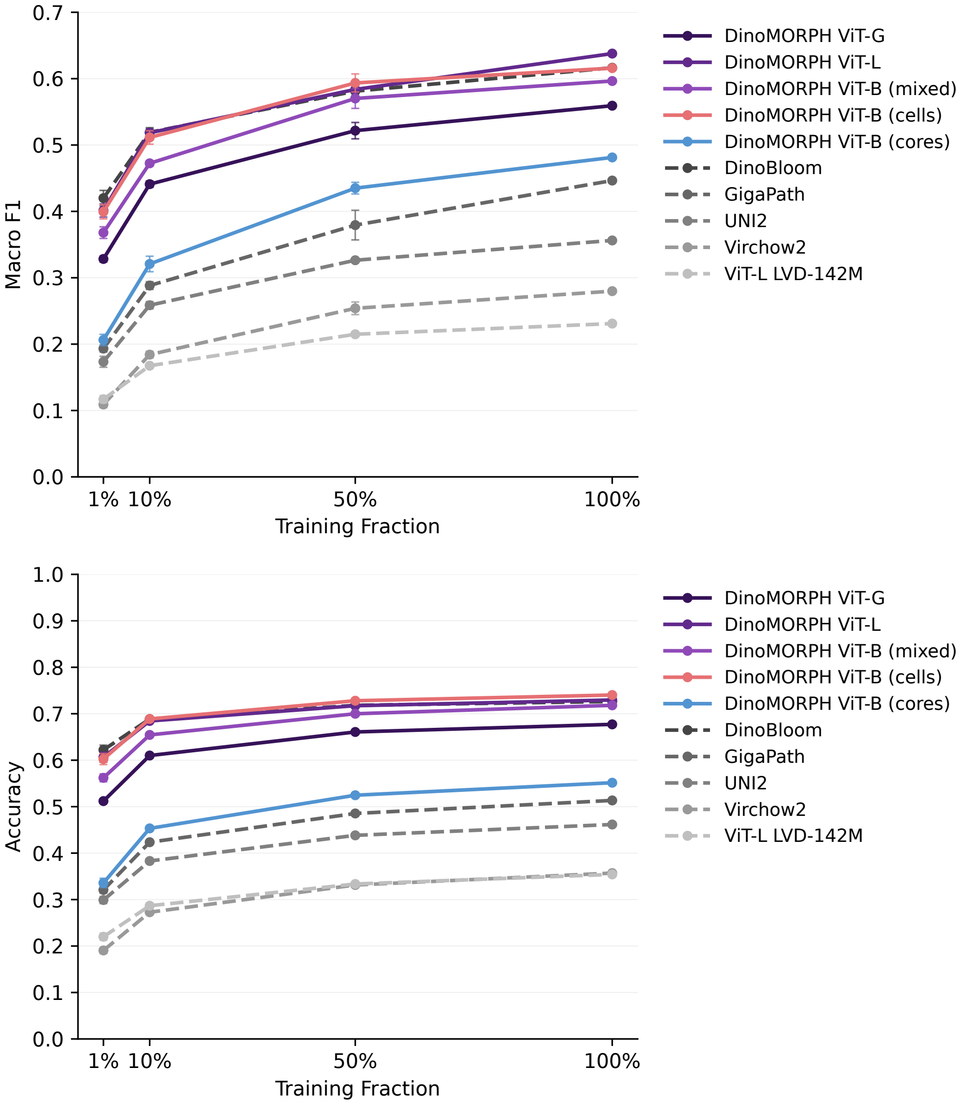


Figure S11: **Label-efficient classification using pretrained representations.** Macro $F_1$ scores obtained using k-nearest neighbor classification ($k = 11$) on the MLL dataset as a function of the fraction of labeled training data available as reference embeddings (1%, 10%, 50%, and 100%). Training fractions are displayed on a logarithmic scale. Solid colored lines represent DinoMORPH variants, while dashed gray lines represent comparison backbones.

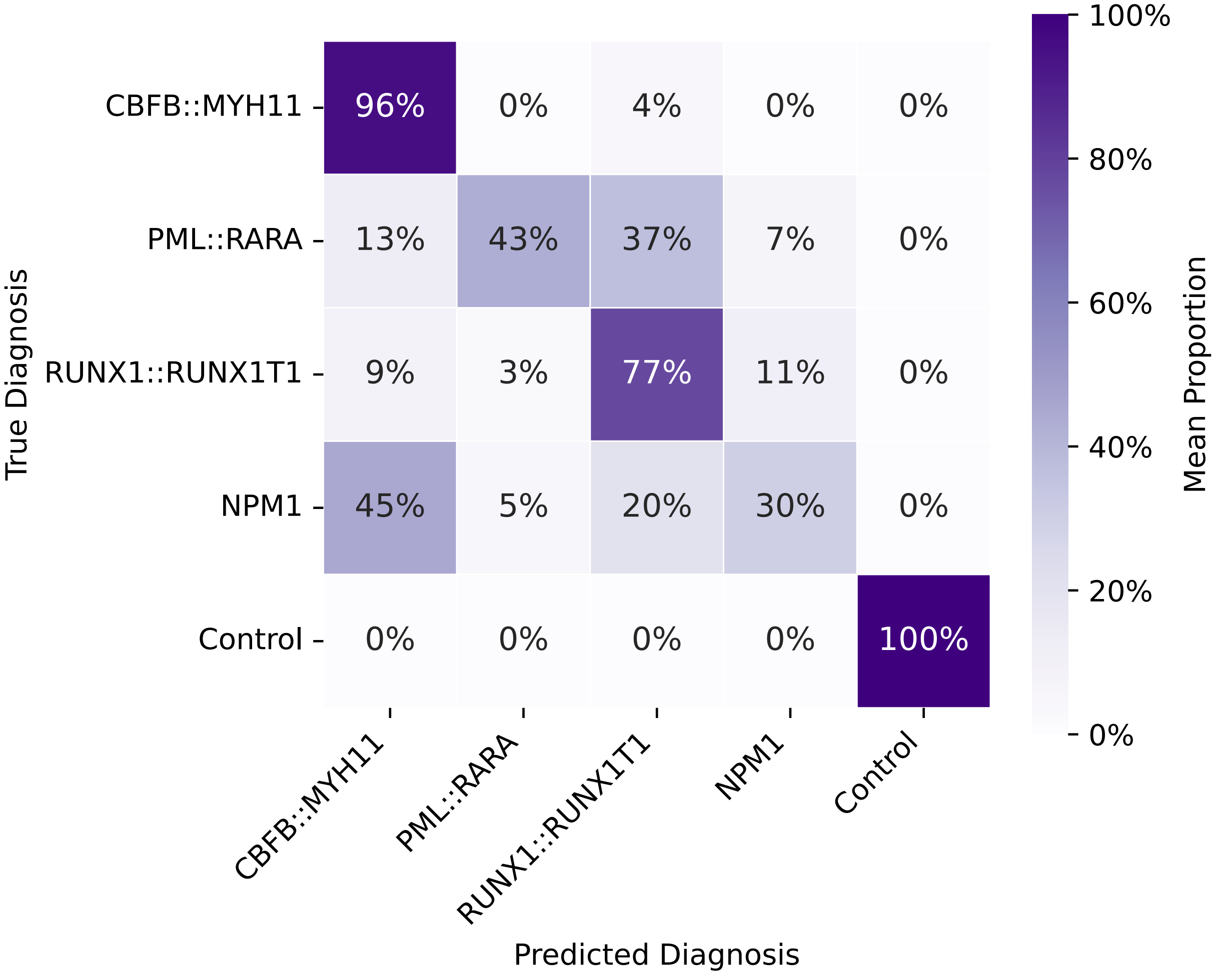


Figure S12: **Row-normalized confusion matrix for AML-Hehr classification with DinoMORPH ViT-L.** Averaged across five models trained using distinct training–validation partitions and evaluated on a common held-out test set ($n = 43$). Values represent the mean proportion of predictions assigned to each diagnostic category.

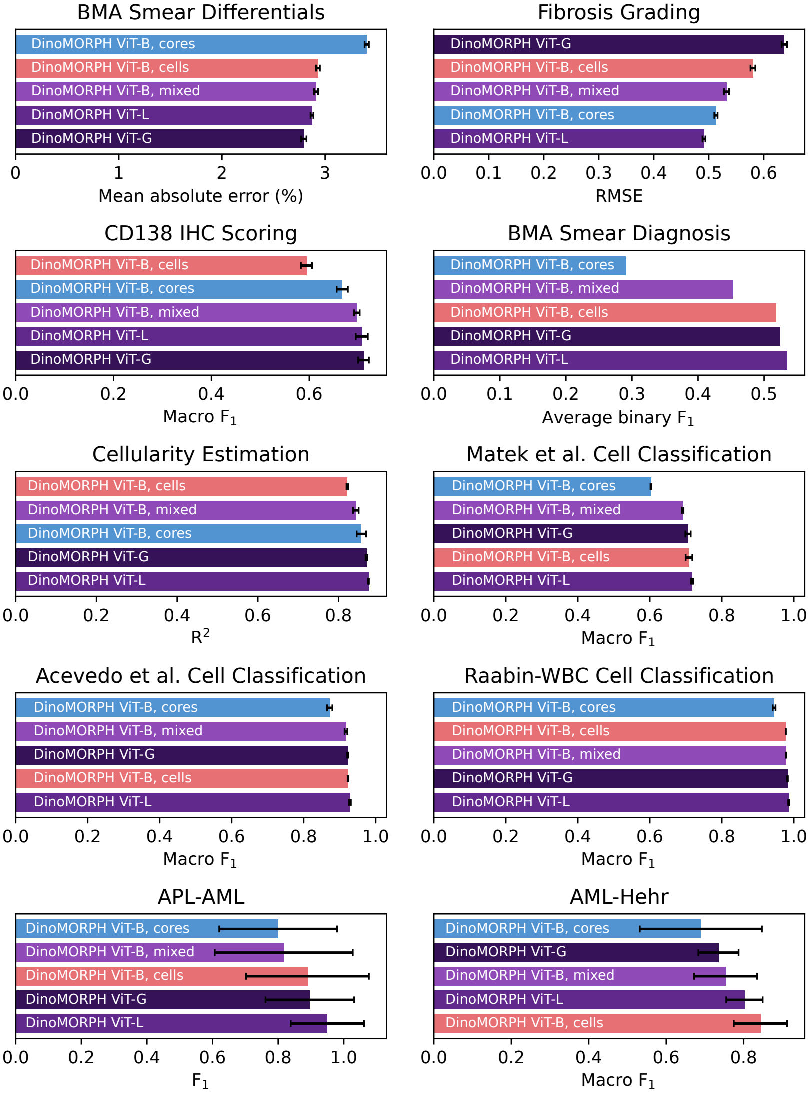


Figure S13: **Aggregate performance across data mixture ablation and backbone capacity experiments.** Mean absolute error on cell differential count and macro $F_1$ for IHC scoring for Vit-B models trained cores only, cells only, or both compared to both DinoMORPH size variants.

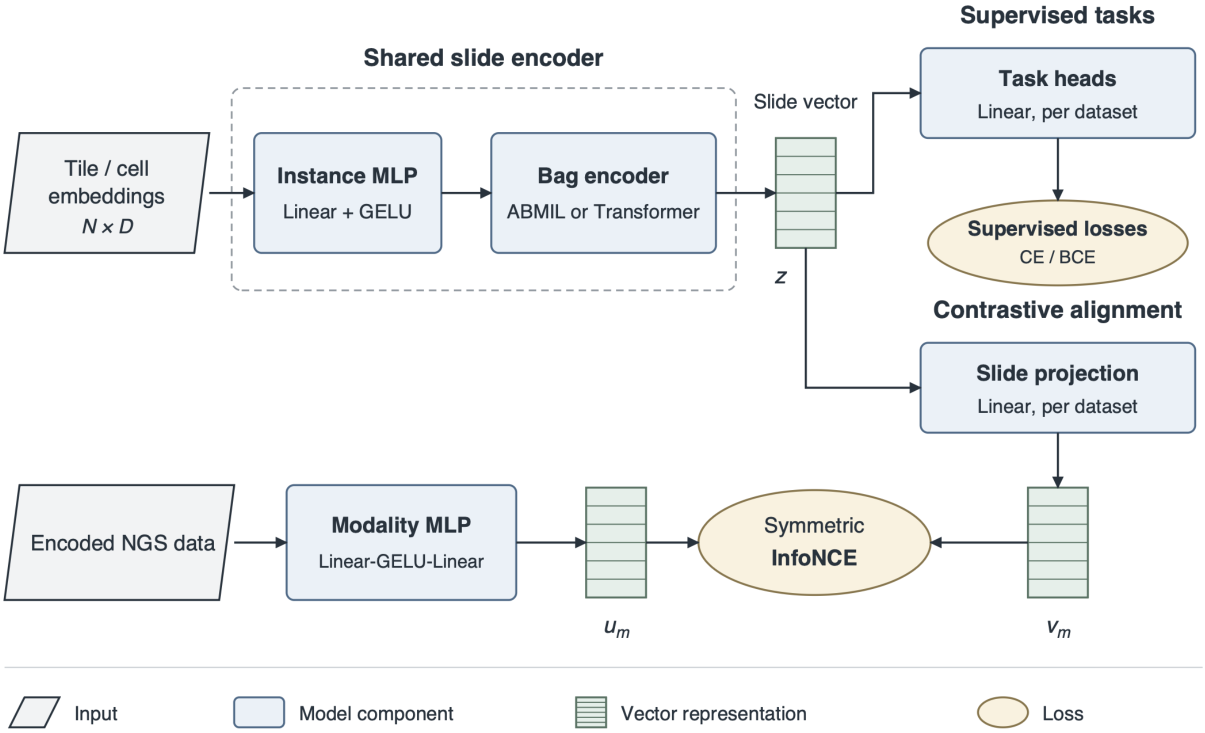


Figure S14: **Model architecture for multi-task and contrastive training experiments.**

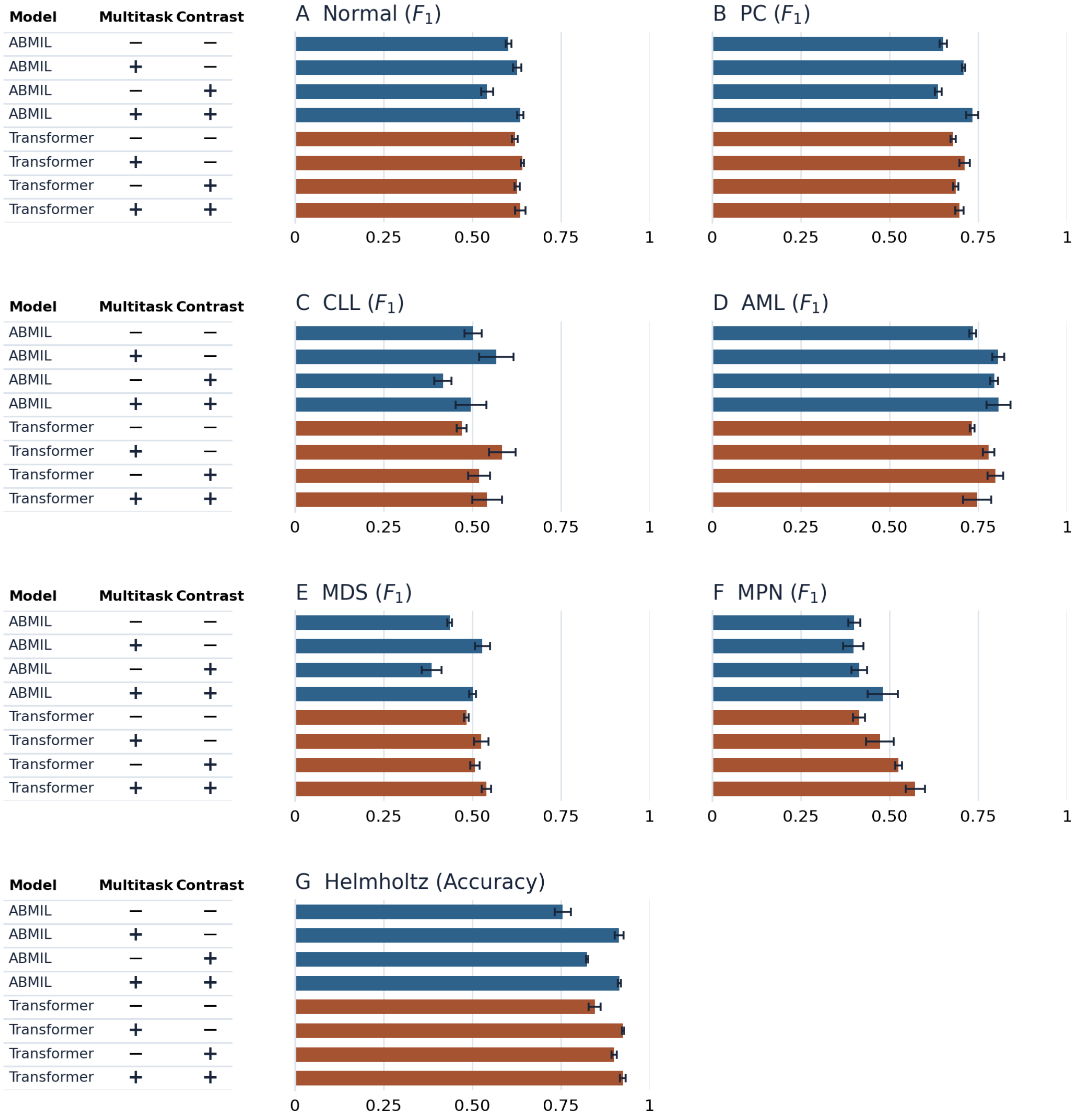


Figure S15: **Task level performance for multi-task and contrastive training experiments.**

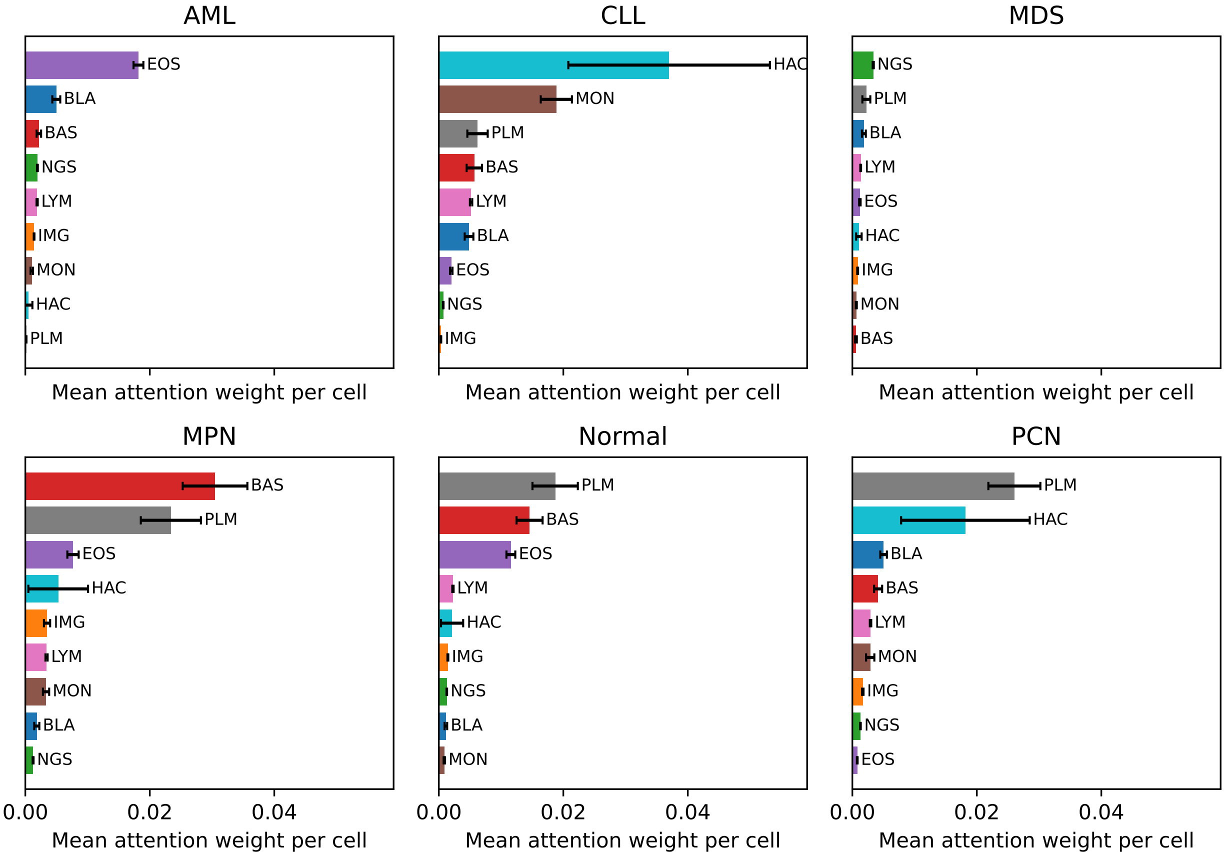


Figure S16: **Attention weights for representative sub-models from our smear diagnosis task.** Each model is trained to classify each diagnosis distinctly. Cell types are predicted using our cell classification model trained on the Matek et al. dataset[28]. Each bar shows the mean per-cell attention weights for each cell class and uncertainty bars represent 95% confidence intervals.

### 3 Supplementary Tables

Table S1: Summary of the cases and diagnoses in the pretraining dataset

| Diagnoses Category | Sub-diagnoses | Count |
|---|---|---:|
| Normal | Normal and non-neoplastic/immune-associated entities | 2,733 |
| Plasma Cell Disorders | Plasma cell dyscrasias (incl. myeloma/MGUS) and related monoclonal immunoglobulin deposition disorders | 2,153 |
| Myeloid Neoplasms | Myeloid spectrum including MDS/CCUS, MPN (incl. CML/CEL), MDS/MPN overlap (incl. CMML), acute myeloid/related (AML, myeloid sarcoma, MPAL, BPDCN), and other myeloid/myeloid-lymphoid entities | 2,986 |
| Mature B-cell Neoplasms | Mature B-cell neoplasms (indolent/leukemic and aggressive), including CLL/MBL/LPL and B-cell lymphomas | 618 |
| Mature T/NK Neoplasms | Mature T/NK neoplasms (T/NK LGL, T-cell leukemias/lymphomas, PTCL subtypes, NK/T entities) | 134 |
| Lymphoblastic Leukemia/Lymphoma (B/T) | B- and T-lymphoblastic leukemia/lymphoma | 159 |
| Mast Cell Disorders | Mast cell disease / systemic mastocytosis | 157 |
| Other | Rare hematologic malignancies and unclassified/missing labels | 30 |
| Total cases | | 8,970 |

Table S2: Adapted hyperparameters from DinoV2

| Hyperparameter | Value |
| --- | ---: |
| Vision Transformer | |
| Patch size | 14 |
| Embedding dimension | 2048 |
| Teacher | |
| momentum | (0.994,1) |
| temperature | (0.04,0.07) |
| warmup epochs | 30 |
| Optimizer | |
| weight decay | (0.04,0.2) |
| base lr | 0.00025 |
| lr | 0.000125 |
| lr warmup epochs | 10 |
| min lr | 0.0001 |
| gradient clipping norm | 3.0 |
| freeze last layer epochs | 1 |
| scaling | Square Root-1024 |
| patch lr multiplier | 0.2 |
| layerwise decay | 1.0 |
| adamw beta1 | 0.9 |
| adamw beta2 | 0.999 |
| DINO | |
| loss weight | 1.0 |
| head prototypes | 131072 |
| head bottleneck dim | 384 |
| head layers | 3 |
| head hidden dim | 2048 |
| KDE | |
| warmup epochs | 30 |
| weight | (0.001, 0.01) |
| concentration | 1.5 |
| ibot | |
| weight | 1.0 |
| mask sample probability | 0.5 |
| mask ratio | (0.1, 0.5) |
| n prototypes | 131072 |
| bottleneck dim | 256 |
| layers | 3 |
| hidden dim | 2048 |

Table S3: **External cell classification benchmarks used for evaluation.**

| Dataset | n total images | n training images | n validation images | n classes | citation |
|---|---:|---:|---:|---:|---:|
| Raabin | 14,514 | 10,175 | 4,339 | 5 | [26] |
| Acevedo | 17,092 | 12,819 | 4,273 | 13 | [27] |
| Matek | 171,373 | 157,246 | 14,127 | 21 | [28] |

Table S4: Stains included in the study, their categories, and diagnostic purpose.

| Stain | Category | Purpose |
| --- | --- | --- |
| *Baseline morphology* | | |
| H&E | Morphology | Hematoxylin and eosin; general tissue architecture and cellular morphology |
| *Structural / special stains* | | |
| Reticulin | Special stain | Highlights reticulin fibers; used to assess marrow architecture and fibrosis |
| BM Iron Stain | Special stain | Detects iron stores in bone marrow; used to diagnose iron deficiency or overload |
| GMS | Special stain | Grocott–Gömöri’s methenamine silver; highlights fungal organisms and basement membranes |
| *B-cell / plasma cell markers* | | |
| IHC CD21 | IHC | Marks follicular dendritic cells and mature B-cells; used in lymphoma classification |
| IHC CD138 | IHC | Plasma cell marker; used to identify plasma cell neoplasms |
| IHC CD10 | IHC | Germinal center marker; expressed in follicular lymphoma and ALL |
| IHC CD20 | IHC | Pan B-cell marker; used to identify B-cell lymphomas and guide therapy |
| *T-cell / immune markers* | | |
| IHC CD3 | IHC | Pan T-cell marker; used to identify T-cell lymphomas and reactive infiltrates |
| IHC CD25 | IHC | IL-2 receptor alpha; marks activated T-cells and Reed-Sternberg cells |
| IHC PD1 | IHC | Marks plasmacytoid dendritic cells; used in blastic plasmacytoid neoplasms |
| IHC GRANZ B | IHC | Granzyme B; cytotoxic T-cell and NK-cell marker |
| *Myeloid / mast / progenitor-associated* | | |
| IHC Mast CT | IHC | Mast cell tryptase; identifies mast cell infiltrates and systemic mastocytosis |
| *Other diagnostic markers* | | |
| ISH EBV | ISH | Epstein-Barr virus in situ hybridization (EBER); detects EBV-associated lymphomas |
| IHC EMA | IHC | Epithelial membrane antigen; marks plasma cells, Reed-Sternberg cells, and carcinomas |
| IHC SOX11 | IHC | Transcription factor; highly specific for mantle cell lymphoma |

Table S5: Performance of DinoMORPH and comparator models across all evaluation tasks. Bold values indicate best performance per task. ↑ higher is better; ↓ lower is better. DinoMORPH models (italicized) are the proposed models. Internal tasks use held-out 2024 accessions; external tasks use publicly available cell classification datasets (Matek et al., Acevedo et al., Raabin-WBC). BMA Dx average binary $F_1$ is the mean across AML, CLL, MDS, MPN, normal, and plasma cell neoplasm categories. Values reported as mean ± SD across seeds where available; BMA Dx average has no SD as it is derived from per-category means.

| | **Internal Tasks** | | | | | **External Cell Classification** | | | **External Diagnosis Tasks** | |
| --- | --- | --- | --- | --- | --- | --- | --- | --- | --- | --- |
| **Model** | **BMA Diff.**<br>$MAE$ **(%)**↓ | **Fibrosis**<br>$RMSE$ ↓ | **CD138 IHC**<br>**Macro** $F_1$↑ | **BMA Dx**<br>**Avg** $F_1$ ↑ | **Cellularity**<br>$R^2$↑ | **Matek**<br>$F_1$↑ | **Raabin**<br>$F_1$↑ | **Acevedo**<br>$F_1$↑ | **AML-Hehr**<br>**Macro** $F_1$↑ | **APL-AML**<br>$F_1$↑ |
| *DinoMORPH ViT-G* | **2.79 ± 0.03** | 0.64 ± 0.00 | **0.71 ± 0.01** | 0.52 | 0.87 ± 0.00 | 0.71 ± 0.01 | 0.98 ± 0.00 | 0.92 ± 0.00 | 0.73 ± 0.05 | 0.90 ± 0.14 |
| *DinoMORPH ViT-L* | 2.87 ± 0.01 | **0.49 ± 0.00** | **0.71 ± 0.01** | **0.53** | 0.87 ± 0.00 | **0.72 ± 0.00** | **0.99 ± 0.00** | **0.93 ± 0.00** | 0.80 ± 0.05 | **0.95 ± 0.11** |
| *DinoMORPH ViT-B (mixed)* | 2.91 ± 0.02 | 0.53 ± 0.00 | 0.70 ± 0.01 | 0.45 | 0.84 ± 0.01 | 0.69 ± 0.00 | 0.98 ± 0.00 | 0.92 ± 0.00 | 0.75 ± 0.08 | 0.82 ± 0.21 |
| *DinoMORPH ViT-B (cells)* | 2.93 ± 0.02 | 0.58 ± 0.00 | 0.59 ± 0.01 | 0.52 | 0.82 ± 0.00 | 0.71 ± 0.01 | 0.98 ± 0.00 | 0.92 ± 0.00 | 0.84 ± 0.07 | 0.89 ± 0.19 |
| *DinoMORPH ViT-B (cores)* | 3.40 ± 0.02 | 0.51 ± 0.00 | 0.67 ± 0.01 | 0.29 | 0.86 ± 0.01 | 0.60 ± 0.00 | 0.95 ± 0.00 | 0.87 ± 0.01 | 0.69 ± 0.16 | 0.80 ± 0.18 |
| DINOBloom ViT-L | 3.10 ± 0.01 | 0.68 ± 0.00 | 0.57 ± 0.01 | 0.44 | 0.85 ± 0.01 | 0.69 ± 0.01 | 0.98 ± 0.00 | 0.92 ± 0.00 | **0.87 ± 0.05** | 0.82 ± 0.13 |
| Virchow2 | 3.55 ± 0.04 | 0.52 ± 0.00 | **0.71 ± 0.01** | 0.23 | **0.88 ± 0.00** | 0.57 ± 0.00 | 0.92 ± 0.01 | 0.85 ± 0.01 | 0.58 ± 0.08 | 0.87 ± 0.10 |
| GigaPath | 3.48 ± 0.02 | 0.55 ± 0.00 | 0.70 ± 0.01 | 0.29 | 0.87 ± 0.01 | 0.66 ± 0.01 | 0.96 ± 0.00 | 0.89 ± 0.00 | 0.78 ± 0.10 | 0.87 ± 0.12 |
| Uni2 | 3.38 ± 0.02 | 0.58 ± 0.00 | 0.70 ± 0.01 | 0.19 | **0.88 ± 0.00** | 0.57 ± 0.00 | 0.94 ± 0.00 | 0.88 ± 0.00 | 0.72 ± 0.06 | 0.81 ± 0.18 |
| ViT-L LVD-142M | 3.54 ± 0.03 | 0.57 ± 0.00 | 0.61 ± 0.01 | 0.28 | 0.82 ± 0.00 | 0.49 ± 0.00 | 0.93 ± 0.01 | 0.85 ± 0.01 | 0.59 ± 0.14 | 0.86 ± 0.19 |

Table S6: Per-category binary $F_1$ scores for the BMA smear diagnosis task (one-vs-rest). Bold values indicate best performance per category. The Average column is the mean across all six diagnostic categories. DinoMORPH models (italicized) are the proposed models. AML = acute myeloid leukemia; CLL = chronic lymphocytic leukemia; MDS = myelodysplastic syndrome; MPN = myeloproliferative neoplasm; PC = plasma cell neoplasm.

| **Model** | **AML** | **CLL** | **MDS** | **MPN** | **Normal** | **PC** | **Average** |
| --- | --- | --- | --- | --- | --- | --- | --- |
| *DinoMORPH ViT-G* | **0.77±0.01** | **0.46±0.02** | 0.42±0.01 | 0.32±0.02 | 0.55±0.01 | 0.62±0.01 | 0.52 |
| *DinoMORPH ViT-L* | 0.73±0.01 | 0.44±0.02 | **0.47±0.01** | **0.36±0.02** | 0.54±0.02 | **0.67±0.01** | **0.53** |
| *DinoMORPH ViT-B (mixed)* | 0.69±0.01 | 0.36±0.01 | 0.37±0.02 | 0.20±0.03 | 0.53±0.01 | 0.56±0.01 | 0.45 |
| *DinoMORPH ViT-B (cells)* | 0.70±0.01 | 0.43±0.02 | 0.41±0.01 | 0.34±0.02 | **0.58±0.01** | 0.65±0.01 | 0.52 |
| *DinoMORPH ViT-B (cores)* | 0.65±0.01 | 0.15±0.04 | 0.23±0.04 | 0.20±0.04 | 0.20±0.05 | 0.32±0.03 | 0.29 |
| DINOBloom ViT-L | 0.67±0.01 | 0.40±0.02 | 0.38±0.01 | 0.33±0.01 | 0.52±0.01 | 0.37±0.02 | 0.44 |
| Virchow2 | 0.56±0.01 | 0.09±0.03 | 0.08±0.01 | 0.05±0.02 | 0.34±0.04 | 0.26±0.01 | 0.23 |
| GigaPath | 0.53±0.01 | 0.15±0.00 | 0.27±0.02 | 0.13±0.03 | 0.41±0.01 | 0.27±0.01 | 0.29 |
| Uni2 | 0.48±0.03 | 0.08±0.00 | 0.05±0.01 | 0.00±0.00 | 0.30±0.05 | 0.25±0.02 | 0.19 |
| ViT-L LVD-142M | 0.64±0.02 | 0.19±0.04 | 0.10±0.04 | 0.12±0.02 | 0.35±0.05 | 0.30±0.01 | 0.28 |

Table S7: Per-category $F_1$ scores for the AML-Hehr subtyping dataset. Bold values indicate best performance per category. DinoMORPH models (italicized) are the proposed models.

| **Model** | **CBFB::MYH11** | **NPM1** | **PML::RARA** | **RUNX1::RUNX1T1** | **Healthy** |
| --- | --- | --- | --- | --- | --- |
| *DinoMORPH ViT-G* | 0.77 ± 0.13 | 0.60 ± 0.16 | 0.68 ± 0.21 | 0.63 ± 0.07 | **1.00 ± 0.00** |
| *DinoMORPH ViT-L* | 0.79 ± 0.08 | 0.65 ± 0.13 | 0.89 ± 0.07 | 0.69 ± 0.18 | 0.99 ± 0.02 |
| *DinoMORPH ViT-B (mixed)* | 0.70 ± 0.11 | 0.68 ± 0.21 | 0.88 ± 0.14 | 0.52 ± 0.19 | 0.99 ± 0.02 |
| *DinoMORPH ViT-B (cells)* | 0.79 ± 0.16 | 0.76 ± 0.11 | 0.92 ± 0.07 | 0.76 ± 0.08 | 0.99 ± 0.02 |
| *DinoMORPH ViT-B (cores)* | 0.64 ± 0.24 | 0.69 ± 0.09 | 0.66 ± 0.35 | 0.47 ± 0.19 | 0.99 ± 0.02 |
| DINOBloom ViT-L | 0.78 ± 0.06 | **0.81 ± 0.05** | **0.95 ± 0.07** | **0.81 ± 0.17** | 0.99 ± 0.02 |
| Virchow2 | 0.39 ± 0.21 | 0.49 ± 0.16 | 0.58 ± 0.22 | 0.46 ± 0.13 | 0.98 ± 0.02 |
| GigaPath | **0.82 ± 0.08** | 0.62 ± 0.18 | 0.72 ± 0.26 | 0.76 ± 0.19 | 0.98 ± 0.03 |
| UNI2 | 0.73 ± 0.11 | 0.57 ± 0.19 | 0.72 ± 0.10 | 0.59 ± 0.15 | 0.99 ± 0.01 |
| ViT-L LVD-142M | 0.54 ± 0.25 | 0.29 ± 0.28 | 0.65 ± 0.17 | 0.51 ± 0.23 | 0.98 ± 0.02 |

Table S8: **Backbone performance on cell classification with varying dataset size.** We show performance for the original 188M tile DinoMORPH dataset, along with 10M, 1M, 100k tile datasets consisting of both curated (by Kmeans clustering) and randomly selected tiles.

| **Backbone** | **Matek** | **Raabin** | **Acevedo** |
| --- | --- | --- | --- |
| *DinoMORPH ViT-L, 188M* | 0.72 ± 0.00 | 0.99 ± 0.00 | 0.93 ± 0.00 |
| DinoMORPH ViT-L, 10M curated | 0.74 ± 0.00 | 0.98 ± 0.00 | 0.93 ± 0.00 |
| DinoMORPH ViT-L, 10M random | 0.71 ± 0.00 | 0.99 ± 0.00 | 0.93 ± 0.00 |
| DinoMORPH ViT-L, 1M curated | 0.73 ± 0.01 | 0.98 ± 0.00 | 0.92 ± 0.00 |
| DinoMORPH ViT-L, 1M random | 0.72 ± 0.02 | 0.98 ± 0.00 | 0.93 ± 0.00 |
| DinoMORPH ViT-L, 100k curated | 0.69 ± 0.01 | 0.97 ± 0.00 | 0.92 ± 0.00 |
| DinoMORPH ViT-L, 100k random | 0.71 ± 0.00 | 0.98 ± 0.00 | 0.93 ± 0.00 |
